# The next generation pays: Elevated soil temperature amplifies the effects of five formulated pesticides in mixture on offspring size and biomass in *Folsomia candida*

**DOI:** 10.64898/2026.12.08.771929

**Authors:** Micha Wehrli, Ann Sofie Aust, Johannes Raths, Andreas Maccagnan, Stine Slotsbo, Mathieu Renaud, Martin Holmstrup, Miriam Langer

**Affiliations:** Swiss Federal Institute of Aquatic Science and Technology - Eawag, Überlandstrasse 133, CH-8600 Dübendorf, Switzerland; Institute for Ecopreneurship, School of Life Sciences, University of Applied Sciences and Arts Northwestern Switzerland (FHNW), Muttenz, Switzerland; Department of Ecoscience, Aarhus University, C.F. Møllers Allé 4, 8000 Aarhus C, Denmark; Swiss Centre for Applied Ecotoxicology, Station 2, 1015 Lausanne, Switzerland

**Keywords:** *Folsomia candida*, pesticide mixture, soil warming, climate change, heat stress, OECD 232, bioaccumulation, soil invertebrates, juvenile biomass

## Abstract

Soil organisms are exposed to pesticide mixtures while soils are warming, yet the risk assessment of pesticides for soil invertebrates relies on reproduction tests at a single temperature. We exposed the springtail *Folsomia candida* to a mixture of five formulated pesticides at 15, 20 (standard test temperature), 24 and 26 °C. With COLLEMBOT, an AI-based image analysis tool, we counted and measured every juvenile, which allowed us to assess total juvenile biomass in addition to the standard endpoint, juvenile number. At 26 °C, juvenile biomass was four times more sensitive to the pesticides than at 20 °C (EC_10_ 10 vs 43 mg kg^−1^), because the pesticides reduced not only the number but also the size of the juveniles. Juvenile number alone did not show this increase in sensitivity at 26 °C. Bioaccumulation, weighted by the toxicity of each compound, was not higher at 26 °C than at 20 °C. It thus cannot explain the stronger effect, which may instead reflect the higher energetic cost of coping with heat and chemical stress at the same time. Standard tests based on juvenile number can therefore underestimate pesticide effects in a warmer climate, and measuring juvenile size by image analysis adds a more sensitive endpoint at little extra cost.

## INTRODUCTION

Global climate change has resulted in a global temperature increase of over 1.5 °C in annual mean temperature compared to pre-industrial levels and current climate models predict the increase will likely reach 2.6 °C by 2100. ^1,2^ Higher mean temperature includes rising frequency and intensity of extreme events such as heat waves.^3^ In addition to climatic changes, the applied toxicity of pesticides is increasing worldwide despite targets to reduce their use. ^4^ Thermal and chemical stressors affect organisms as isolated factors ^5,6^ but also act in combination which is one of the reasons for the decline of global biodiversity. ^7–10^ Consequently, it is important to understand and quantify the combined effects of these two stressors and to consider how regulatory testing of pesticides could account for their combined action.

Pesticides are found ubiquitously in all compartments of the planet, such as air, clouds, sediment, water, ice and soil ^11–16^, as well as in biota. ^17–19^ Recently, a study found that pesticide residues, which were found in 373 crop and off-crop soils in 26 EU countries, had the second strongest impact on soil biodiversity patterns. ^20^ Pesticide residue mixtures also pose a threat to soil-dwelling organisms, such as collembolans, as shown in recent studies. ^21–23^

Rising air temperatures translate to rising soil temperatures ^24–26^, and in Central Europe, the intensity of soil heat extremes is increasing 0.7 °C per decade faster than that of air heat extremes. ^3^ Rising temperatures and pesticides can interact synergistically, i.e. their combined effect is larger than expected from adding the effects of the single stressors ^27–30^; whether they do depends on the intensity of each stressor. Such synergism has been shown for a range of pollutants from metals to single pesticides ^27,30–35^ and for pesticide mixtures. ^36^ These interactions can partly be explained by temperature-dependent toxicokinetics (TK), such as faster uptake and biotransformation. ^37–40^ In soil-dwelling organisms, high but permissive temperatures have been shown to increase the uptake rate more than the elimination rate ^27,32,41^, which may be an important part of the synergistic interactions between chemical and thermal stress.

In addition to warming, climate change alters soil moisture, and summer droughts are becoming more frequent in large parts of the world. Collembolans mainly take up pesticides from the pore-water film via the cuticle or the ventral tube. ^42,43^ In *F. candida*, dry soil lowered the uptake rate of phenanthrene ^44^ but increased its bioaccumulation after four weeks of exposure. ^45^ Moreover, the reproduction of *F. candida* is highly sensitive to small decreases in soil water potential ^46^, and soil moisture can change pesticide bioavailability. ^47^ How temperature and soil moisture jointly affect the bioaccumulation of pesticide mixtures in soil invertebrates has, to our knowledge, not been studied.

In recent years, many studies have called for an update to regulatory processes in light of mixtures and climate change, which go beyond determining the concentration of pollutants. ^48,49^ In the regulatory risk assessment of pesticides, mixtures are currently only considered for products with multiple active ingredients, whereas the co-occurrence of residues from different products in soil is not assessed, although the effects of co-occurring pesticides on survival and reproduction of soil-dwelling organisms have been shown to be mostly additive. ^18,21,23,50^ Furthermore, soil temperatures above or below the physiological optimum that are not lethal but reduce growth and reproduction are currently not considered in risk assessment, despite evidence supporting their inclusion, both for single substances ^27^ and for mixtures. ^28^

Collembolans inhabit almost all of Earth’s land surfaces ^51^ and detrimental effects on collembolans would affect predator-prey interactions, impact soil food webs and nutrient cycles leading to a decrease in ecosystem services. ^51,52^ In soil risk assessments, collembolans such as *Folsomia candida* are used as a surrogate species focusing on survival and reproduction endpoints. Other sublethal endpoints, such as body size (growth), developmental traits (molting), population biomass or population structure are not considered, although effects on these traits can translate to population level effects. In *F. candida*, slower growth delays reproductive maturity and thus the time to first oviposition, a demographic lag that by itself reduces lifetime reproductive output and population growth rate while the standard reproduction endpoint (juvenile number) is itself the product of juvenile mortality, egg production and hatchability, all three of which can respond at lower concentrations than survival, making reproduction-based endpoints more sensitive and selective than survival alone.^53^ Mean body length used as a measure of somatic growth, for instance, has been shown to decline proportionally to pesticide concentrations. ^27,53^ Furthermore, *F. candida* lays eggs in discrete clutches every 5-7 days under optimal conditions ^54,55^, thus the population at test termination is a mixture of cohorts of juveniles of different ages and body sizes. Pesticide-induced delays of egg-laying and development should therefore be detectable as shifts in cohort composition, an endpoint that is not part of the OECD 232 test and has rarely been quantified, likely because measuring every juvenile by hand is laborious. With AI-based counting systems such as COLLEMBOT ^56^, which automatically count and measure the size of organisms, these measurements are now available for standard tests, with no change to experimental practices.

In the current study, we exposed collembolans (*F. candida*) to a defined mixture of five formulated pesticides, based on residue data from agricultural soils in Switzerland ^57^, at four temperatures from below to above their reproductive optimum of about 22–24 °C (15, 20, 24 and 26 °C; 20 °C is the OECD 232 test temperature). We tested (i) how temperature and soil moisture affect bioaccumulation and biotransformation and if temperature effects on bioaccumulation can help to explain toxic effects, (ii) whether the effects of the pesticide mixture on adult growth and reproduction, mean juvenile body size, total juvenile biomass and the cohort structure of the juveniles are amplified by realistic increases in soil temperature, and (iii) whether endpoints based on body size are more sensitive to pesticides than standard juvenile counts.

## MATERIALS AND METHODS

### Pesticide mixture and soil spiking

The soil was pre-spiked with a mixture of five formulated pesticides: two herbicides (Cargon^®^ S: clomazone, Sugaro^®^ Gold: metamitron), two fungicides (Slick^®^: difenoconazole, Maxim^®^ 100 FS: fludioxonil), and one insecticide (Pirimor^®^: pirimicarb; Table SI.A.4.1) at nine nominal concentrations (Control = 0; C1–C8 = 0.8, 8.2, 21, 41, 61, 82, 102 and 180 mg a.s. kg^-1^ dry soil; sum of the five active substances, hereafter mg kg^-1^). The five active substances co-occur in Swiss agricultural soils ^57^ and were combined at an equitoxic *EC_10_* ratio for *F. candida* reproduction (Table SI.A.4.3; single-substance toxicity: Table SI.A.4.2). ^50^ Spiking, equilibration and water-content adjustment followed OECD 232. ^58^

### OECD 232 reproduction test at four temperatures

For the effect tests, each vial (30 g dry soil) received 10 age-synchronized animals and was incubated in darkness at 15, 20, 24 or 26 °C (Refritherm 2000 and Memmert climate chambers) for 28 days, or for 42 days at 15 °C to compensate for slower development. Each treatment had four replicate vials (controls: five). Vials were aerated twice per week and the animals fed dried baker’s yeast *ad libitum*. The soil temperatures, logged with Tinytag data loggers (Gemini Data Loggers, UK), were 15.1 ± 0.2, 20.1 ± 0.3, 24.3 ± 0.2 and 25.5 ± 0.4 °C (mean ± SD; Table SI.A.2.1), including temperatures below and above the optimal temperature for *F. candida* reproduction (≈ 22–24 °C) and extending into the sub-optimal but non-lethal low and high range. ^27,33,59^ Reproduction tests were also run at the drier soil water potentials (−10, −20 and −40 kPa), but they did not produce enough juveniles to meet the OECD 232 validity criteria. Thus, all effect analyses are restricted to −5 kPa (54 % WHC), which met the OECD 232 validity criteria (Table SI.A.3.1). Soil moisture and pH (1 M KCl) were measured following OECD 232 in separate vials at test start for each concentration level and soil water potential, and at test end for each concentration level and temperature at −5 kPa (Table SI.B.21).

### Bioaccumulation test at four temperatures and soil moistures

To test the influence of temperature and soil moisture on bioaccumulation, 50 randomly selected non-synchronized adults from the same mass culture were exposed to one mixture concentration C4 (41 mg kg^-1^ dry soil) in a full factorial design of temperature (15, 20, 24 and 26°C) and SWP (−5, −10, −20 and −40 kPa) (water retention curve of LUFA 2.2; SI.A.1; Züger, 2026). After 7 and 28 days, 40 adults were collected, weighed in pre-weighed 2 ml tubes (wet weight, ww; Sartorius Micro SC 2 microbalance, ± 1 µg; Sartorius AG, Goettingen, Germany) and frozen at −20 °C (91 samples, n = 3). No kinetic investigations were performed as a previous study showed that steady state in collembolans was reached rapidly (time to 95 % of steady state 0.1–0.9 days for all five compounds at 20 °C).^50^ Soil was sampled at the start and end of the exposure for pesticide concentrations (LC-MS/MS; Table SI.B.1).

### Counting of collembolans

Animals were extracted by water flotation with black ink (Brilliant Black, Pelikan) as described in OECD 232, and each replicate was photographed in a standardized photo chamber as described in the COLLEMBOT SI. Adults were counted manually after flotation, and juvenile numbers and individual body lengths were obtained with COLLEMBOT. ^56^ COLLEMBOT (YOLOv11-based model, confidence threshold 0.732) detects each animal on the photo and measures its length in pixels, which were converted to mm using the scale of the photo chamber (66 px per mm) and corrected for the antennae (see Body size and biomass).

### Chemical analysis

Pesticides in soil and collembolans were extracted and analyzed by LC-MS/MS with the methods established for these compounds in our previous study ^50^ (soil: QuEChERS protocol of Rösch et al. ^60^; details in SI.A.4; recoveries and LOQs in Table SI.A.4.8). Collembolans (pooled samples of 40 adults from the bioaccumulation exposures) were extracted with 1 ml acetonitrile by ultrasonication and centrifugation (SI.A.4). An internal standard mix was added to all extracts, which were analyzed on a triple-quadrupole LC-MS/MS system (Agilent 6495; electrospray ionization in positive and negative mode; multiple reaction monitoring; Acquity UPLC HSS T3 column; water and methanol, both with 0.1 % formic acid). Concentrations were corrected for recovery when it deviated by more than 20 %, and values below the LOQ were set to LOQ/2. All effect concentrations refer to measured concentrations: for each concentration level and temperature, the concentration of each active substance was the geometric mean of its measured start and end concentrations, and the exposure concentration was the sum of the five substances (Table SI.A.4.9). Measured concentrations were close to nominal, and only metamitron and pirimicarb decreased during the exposure (median end/start ratio 0.86 and 0.81; Table SI.B.2). Bioaccumulation factors (BAF, kg dry soil kg^-1^ wet weight) were calculated as BAF = C_animal_/C_soil_, i.e. the recovery-corrected body residue (n= 3; mg kg^-1^ ww) divided by the soil concentration (n= 1; mg kg^-1^ dry soil) (SI.A.4). In the same extracts, the twelve biotransformation products (TPs) found in our previous study were quantified, four of them semi-quantitatively with the calibration of the parent compound (4′,5-dihydroxy-clomazone: of aromatic-hydroxy-clomazone) due to the lack of reference standards (SI.A.4; Table SI.A.5.3).

### Data analysis

All statistical analyses were done in R 4.4.2, and p ≤ 0.05 was considered significant. The p-values of the temperature shifts of the effect concentrations were not adjusted for multiple comparisons. The input data, R scripts and all result tables are available on GitHub (https://github.com/MichaWehrli/next-generation-pays); absolute juvenile and adult numbers are given per treatment in Table SI.A.3.2 and per vial in Table SI.B.3.

#### Bioaccumulation and biotransformation

The bioaccumulation factor (BAF) under steady state conditions was calculated as the ratio of internal concentration at each time (*C_tissue_*, mg kg^-1^ wet weight) and time-matched soil concentration (*C_soil_*, mg kg^-1^ dry weight) at the end of exposure (day 7 and 28, respectively):

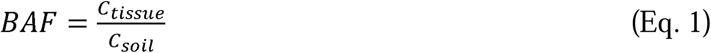

The molar ratio of the summed biotransformation products (BTP) of each parent (P) in the tissue (BTP/P), was calculated.

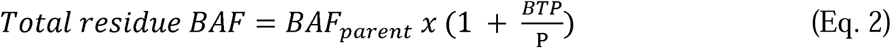

The total-residue BAF measures accumulation irrespective of transformation: if it stays constant while the parent BAF decreases, the parent is transformed faster rather than taken up less.^61^ To estimate if temperature effects on toxicokinetics caused observed differences in reproduction, the changes in BAF and BTP/P ratio between the different temperature and soil-moisture treatments were tested using a linear mixed model (compound × (temperature + SWP + day)) (SI.A.5).

Additionally, the BAF changes relative to 20 °C were weighted by an internal toxic-unit approach (the share divided by its single-substance soil *EC_10_*; TK scaling factor) and used to rescale the concentration axis of the 20 °C concentration–response curve (SI.A.7). The BAFs were taken at −5 kPa (54 % WHC), the soil moisture of the reproduction tests, from the mixed model including the compound-specific temperature × moisture interaction (SI.A.5).

#### Reproduction dose-response

Juvenile numbers were expressed as a percentage of the control mean of each temperature and fitted against the measured concentrations with a two-parameter Weibull model (W1.2; *drc* package ^62^), for all temperatures and endpoints. The 95 % confidence intervals of the *EC_10_*, *EC_20_* and *EC_50_* and all comparisons of *EC_x_* values are based on a parametric bootstrap (1000 data sets simulated from the fitted curve and refitted; bias-corrected percentile intervals). Temperature shifts were expressed as *EC_x_*(20 °C) / *EC_x_*(T), with 20 °C (OECD 232 standard) as reference. The expected response under independent action (IA) of temperature and mixture was the 20 °C mixture response multiplied by the relative control response at test temperature T (control mean at temperature T divided by the control mean at 20 °C). The mixture curve was predicted by concentration addition (CA) of the single-substance curves ^50^ for the measured composition at each temperature (mean share of each compound at C4–C8; SI.A.7) and compared with the observed *EC_10_* by the model deviation ratio. ^63^

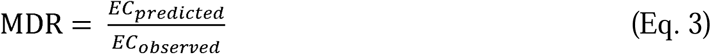

The TK scaling factor was based on the parent compounds only. TPs can be less or more toxic than their parent ^64,65^ but specific effect data for collembolans exist only for the TP difenoconazole-alcohol ^66^ (SI.A.7). The internal toxic units and the physiological time ^67^ (Arrhenius temperature, *T_A_*= *E_a_*/*R*, of *F. candida*, 9812 K, i.e. an activation energy of 82 kJ mol^-1^) are described in SI.A.7 and SI.A.10.

#### Body size and biomass

In each vial, the n largest detections (n = number of adults counted manually) were classified as adults and all others as juveniles. Mean per-juvenile and per-adult dry mass per replicate (see below) were analyzed with linear models (dry mass ∼ concentration × factor(T)) and Type II ANOVA (Table SI.B.4), and the per-temperature slopes were compared with Holm-adjusted contrasts (emmeans package); body lengths were analyzed in the same way (SI.A.8). Adult growth was expressed relative to the dry mass at test start, calculated from the mean body length at test start (0.9 ± 0.2 mm, mean ± SD, n = 3089; 10–12 days old), as fold change (M_end_/M_start_) and as specific growth rate, ln(M_end_/M_start_) per day, which allows comparison between the longer test at 15 °C and the other temperatures. The number of adults recovered per vial was analyzed with a quasi-Poisson GLM.

COLLEMBOT measures length including the antennae (rear end to antenna tip), whereas the allometric equation uses body length (rear end to the front of the head capsule, between the antennae); both were measured by hand (ImageJ) on 408 animals across eight photos (control and C7 at each temperature) to derive a correction (SI.A.8; Figure SI.A.8.1). Based on these measurements, body length was calculated as 0.829 × COLLEMBOT length (95 % CI 0.826–0.832). The antennae share showed no detectable dependence on body size, temperature or treatment (SI.A.8; Figure SI.A.8.1). Without this correction, dry mass would be overestimated by 75 %. Per-individual dry mass was estimated from corrected body length(L) with the allometric equation for *F. candida*. ^68^

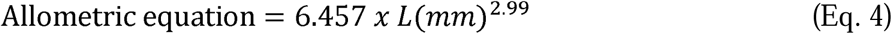

Total juvenile dry biomass per replicate (sum of all juveniles, % of control) was fitted with the same Weibull model as juvenile numbers and mean per-juvenile and per-adult dry mass were analyzed as described above. Count-based EC_x_ (EC_x,count_; from juvenile number, the standard OECD 232 endpoint) and biomass-based EC_x_ (EC_x,biomass_; from total juvenile biomass) were compared with the amplification ratio (% by which the biomass-based EC_x_ was lower), with bootstrap 95% confidence intervals.

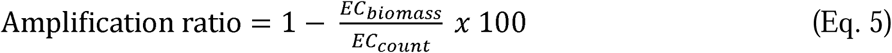

Because both endpoints were measured in the same vials, their residuals were simulated jointly in this bootstrap (bivariate normal distribution with the observed residual correlation; SI.A.6).

#### Cohort structure changes

*F. candida* lays eggs in batches, so the juveniles in a vial at the end of the test form size cohorts, each corresponding to one egg batch (clutch). If pesticides delay egg laying, egg development or growth, juveniles shift from older (larger) to younger (smaller) cohorts. To identify these cohorts, the length distribution of the control juveniles at each temperature was described as a sum of normal distributions (Gaussian mixture model, GMM; *mclust* ^69^; 1–5 components with variable variance, number selected by Bayesian information criterion (BIC)). Because the lengths within one cohort are not always normally distributed, one cohort can be described by two components; components whose means were less than 0.10 mm apart, i.e. less than about one juvenile molt increment (estimated at 0.08–0.18 mm from a hatchling length of 0.31 mm and maturity at about 0.9 mm in the sixth instar ^54,70^), were therefore combined into one cohort. These control cohorts served as the reference for all concentrations. For each juvenile, the model gives the probability of belonging to each component; summed per cohort, these give the probability of belonging to each cohort, and the juvenile was assigned to the most probable cohort. All three tests assess the same feature — the proportion of juveniles per cohort, relative to the control — from different angles. First, each cohort’s proportion was regressed against concentration, with the control as the zero point (quasi-binomial GLM; odds ratios (OR) per 100 mg kg^-1^; Benjamini–Hochberg-adjusted (BH)), to test for a concentration-dependent trend. Second, whether cohort composition shifted from control at all, without assuming which cohort was affected, was tested per temperature with a permutation test on all cohorts jointly (999 permutations). Third, each concentration was compared directly with the control (concentration as a factor; Dunnett-adjusted) to identify from which concentration the shift became detectable.

## RESULTS AND DISCUSSION

We first present the bioaccumulation of the five compounds, i.e. their internal exposure, because it is needed to judge whether uptake explains the temperature effects on toxicity, and then the effects in the order in which the endpoints build on each other: juvenile number as the standard OECD 232 endpoint, and then the more novel endpoints enabled by COLLEMBOT, ^56^ total juvenile biomass and mean per-juvenile dry mass, adult dry mass and finally the cohort structure.

### Bioaccumulation: compound-specific effects of temperature and soil moisture

Bioaccumulation factors and BTP/P ratios between compounds differed by more than one order of magnitude (Figure 1). The BAF was highest for clomazone (0.39–1.1 kg kg^-1^) and lowest for difenoconazole (0.03–0.04) (Figure 1; Table SI.A.5.2). Temperature changed the BAF of three compounds along the temperature gradient (15 to 26 °C): it increased 2.7-fold for clomazone and decreased by 46 % for metamitron and by 25 % for fludioxonil (day 28; Figure 1a; Table SI.B.5). A different study on phenanthrene in potworms (*Enchytraeus albidus*) also reported an increase of BAF (two-fold from 5 – 25 °C). ^41^

**Figure 1.**
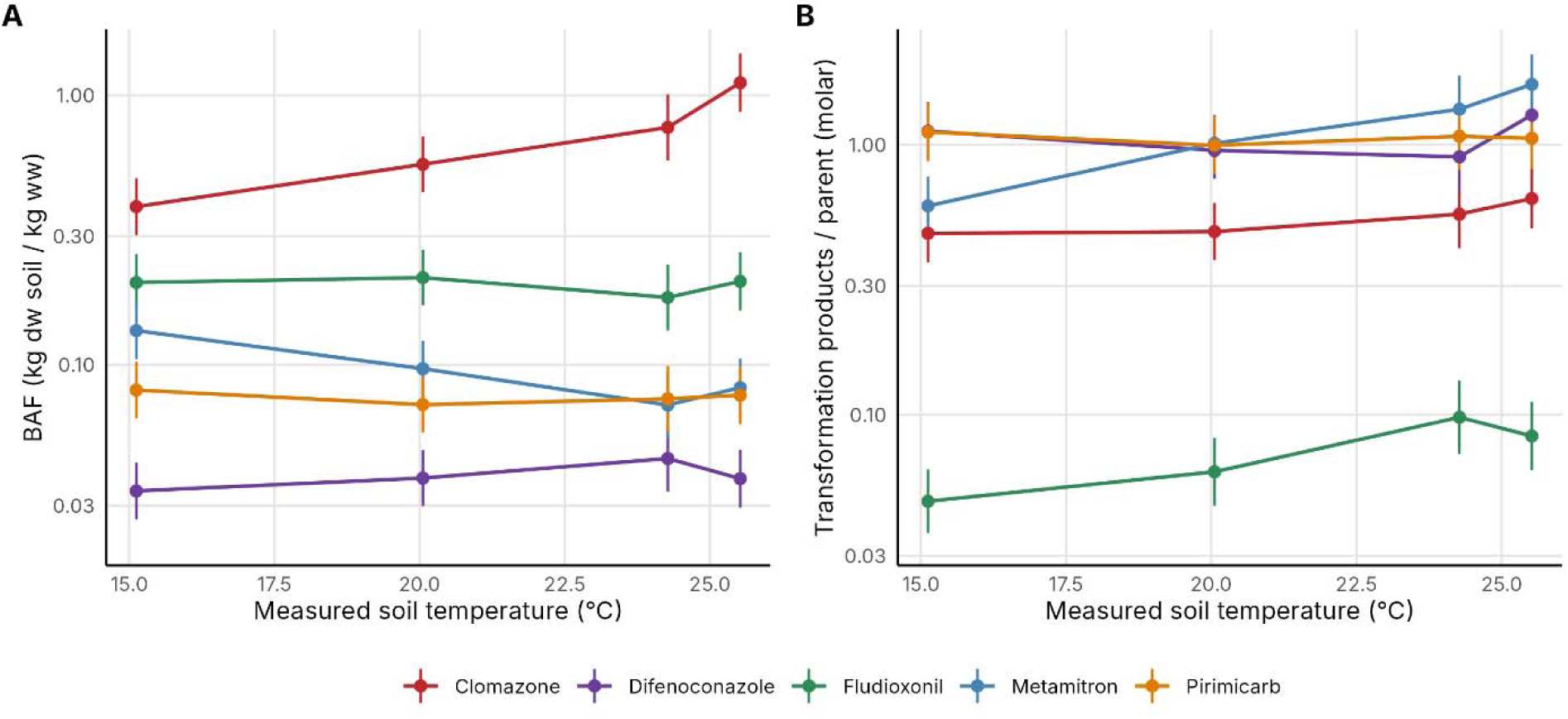
Bioaccumulation factors (BAF, kg dry soil kg^-1^ wet weight) of the five mixture components (a) and molar ratio of the summed biotransformation products to the parent in the tissue (BTP/P; b) in adult *F. candida* exposed to C4 (41 mg kg^-1^), against the measured soil temperature. Points: estimated marginal means (± 95 % CI) of the linear mixed models, averaged over both sampling days (7 and 28) and over the soil water potentials. The soil-water-potential panels are shown in Figure SI.A.5.2.

Biotransformation products in the present study made up a large proportion of the body residues: their median share of the total molar residue was 51–57 % for metamitron, pirimicarb and difenoconazole, 35 % for clomazone and 6 % for fludioxonil (Figure SI.A.5.3). The lower metamitron BAF at higher temperatures could be explained by increasing biotransformation: from 15 to 26 °C, its BTP/P increased 2.8-fold (Figure 1b), mainly by the deamination pathway (desamino-metamitron; SI.A.5) whereas the total body residue (parent and biotransformation products) remained stable across temperatures. (Table SI.A.5.5). The present results indicate that biotransformation can be an important regulator of temperature dependent accumulation. However, patterns of bioaccumulation has been shown to revert if critical temperature thresholds are exceeded: in *F. candida*, heat stress delayed the detoxification of phenanthrene, raising its BAF by about 70%. ^32^ A different study demonstrated, that toxicokinetic trends can also shift temporally: the BAF of fluazinam increased up to 10-fold from 20 to 28 °C in the first week of exposure after four week, the parent compound converged but its metabolite hydroxyl-fluazinam, which dominated the total residue, continued to increase disproportionately at high temperature%. ^27^

Soil moisture was a secondary factor in this study, because the reproduction tests were valid only at −5 kPa. Drier soil lowered the BAFs of metamitron, fludioxonil and pirimicarb by 34–59 % from −5 to −40 kPa, but not those of clomazone and difenoconazole (Figure SI.A.5.2a; Table SI.B.5), and the effects of temperature and soil moisture interacted (Figure SI.A.5.1; Table SI.A.5.1). Lower BAFs in drier soil agree with the pore-water film as the main exposure route ^42^ and point to reduced water-mediated uptake rather than lower availability (SI.A.5).

### Reproduction: *EC_10_* lowest at the optimal reproductive temperature

Reproduction declined with rising mixture concentration at all temperatures (Figure 2a, Table 1). Count-based *EC_10_* values were lowest at the reproductive optimum (24 °C; 30 mg kg-1), where control juvenile counts were highest, but the mixture was 2.1-fold more toxic than at 20°C (bootstrap p = 0.026; Table SI.B.7). Internal exposure may also have been higher at 24 °C: the TK scaling factor of 1.47 (SI.A.5) predicts an EC_10_ of 42 mg kg^-1^ (MDR 1.4; Table SI.A.7.1), although the increase in internal toxic units was not significant (p = 0.14; Table SI.A.7.3). Toxicity being highest at the reproductive optimum contrasts with the common view that stressor interactions become stronger toward the thermal limits ^27,33^; besides a possibly higher internal exposure, an increased energetic burden when high reproductive demand coincides with detoxification costs may contribute. ^32,71^ Similarly, Kristiansen et al. found that in a warm-adapted population of *Hypogastrura viatica*, imidacloprid reduced egg production relative to unexposed controls by 41 % at 15 °C and by 74 % at 20 °C, which the authors attributed to more energy being invested in faster growth, development and reproduction at higher temperatures, leaving less for maintenance. ^72^ Physiological time (SI.A.10) offers a partial explanation: the test at 24 °C lasted 1.6 times longer than at 20 °C, and if effects scaled with concentration × physiological time (Haber’s rule), this alone would give an EC*_10_* of 38 mg kg^-1^ (observed 30; Table SI.A.10.2). This assumes that uptake, damage and reproduction all scale with the same Arrhenius temperature. Both the higher internal exposure and the longer physiological duration may contribute to the lower EC_10_ at 24 °C, but they are not independent and cannot simply be added. At 26 °C, however, the EC*_10_* (47 mg kg^-1^) did not differ significantly from 20°C despite an even longer physiological duration. This suggests that above the thermal optimum, reproduction no longer speeds up with temperature, so physiological time overestimates the effective test duration at 26 °C. At 15 °C, the *EC_10_* was similar to that at 20 °C (p = 0.46). The temperature differences were largest at the *EC_10_* and decreased at higher effect levels: at the *EC_50_*, the count-based values at 15–26 °C differed by at most 1.2-fold from that at 20 °C (significant only at 26 °C, p = 0.016; Figure SI.A.6.1). It is noteworthy that the importance of temperature is highest at the low-effect range which is the most relevant in regulatory risk assessment. Other examples in the literature have reached a similar conclusion. For example, for a fungicide formulation, Fontelis 20 SC (penthiopyrad), higher temperature likewise lowered the LOECs in *F. candida*, and the differences between temperature and moisture scenarios appeared mainly at low concentrations. ^73^

**Table 1.** *EC_10_* and *EC_50_* (mg kg^-1^ dry soil; 95 % bootstrap confidence intervals in parentheses) of the pesticide mixture for juvenile number (standard OECD 232 endpoint) and total juvenile biomass of *F. candida* at four soil temperatures (two-parameter Weibull models, measured concentrations). Fold change = *EC_x_*(20 °C)/*EC_x_*(T); values > 1 indicate higher toxicity than at the standard test temperature of 20 °C. Bold: significant shift (parametric bootstrap; * p < 0.05, ** p < 0.01; exact p values in Table SI.B.7). *EC_20_* and all other estimates: Table SI.B.10.

| **T (°C)** | **Juvenile number (OECD 232)** |  |  |  | **Total juvenile biomass** |  |  |  |
|  | **EC<sub>10</sub>** | **Fold change** | **EC<sub>50</sub>** | **Fold change** | **EC<sub>10</sub>** | **Fold change** | **EC<sub>50</sub>** | **Fold change** |
|---|---|---|---|---|---|---|---|---|
| **15** | 52<br>(31–65) | 1.2 | 111<br>(102–131) | 1.0 | 40<br>(20–54) | 1.1 | 96<br>(84–112) | 1.0 |
| **20** | 61<br>(36–73) | – | 116<br>(108–131) | – | 43<br>(15–61) | – | 95<br>(81–112) | – |
| **24** | 30<br>(11–39) | **2.1\*** | 101<br>(91–125) | 1.2 | 27<br>(11–36) | 1.6 | 90<br>(79–110) | 1.1 |
| **26** | 47<br>(33–55) | 1.3 | 98<br>(92–110) | **1.2\*** | 10<br>(2.7–16) | **4.3\*** | 62<br>(49–80) | **1.5\*\*** |

**Figure 2.**
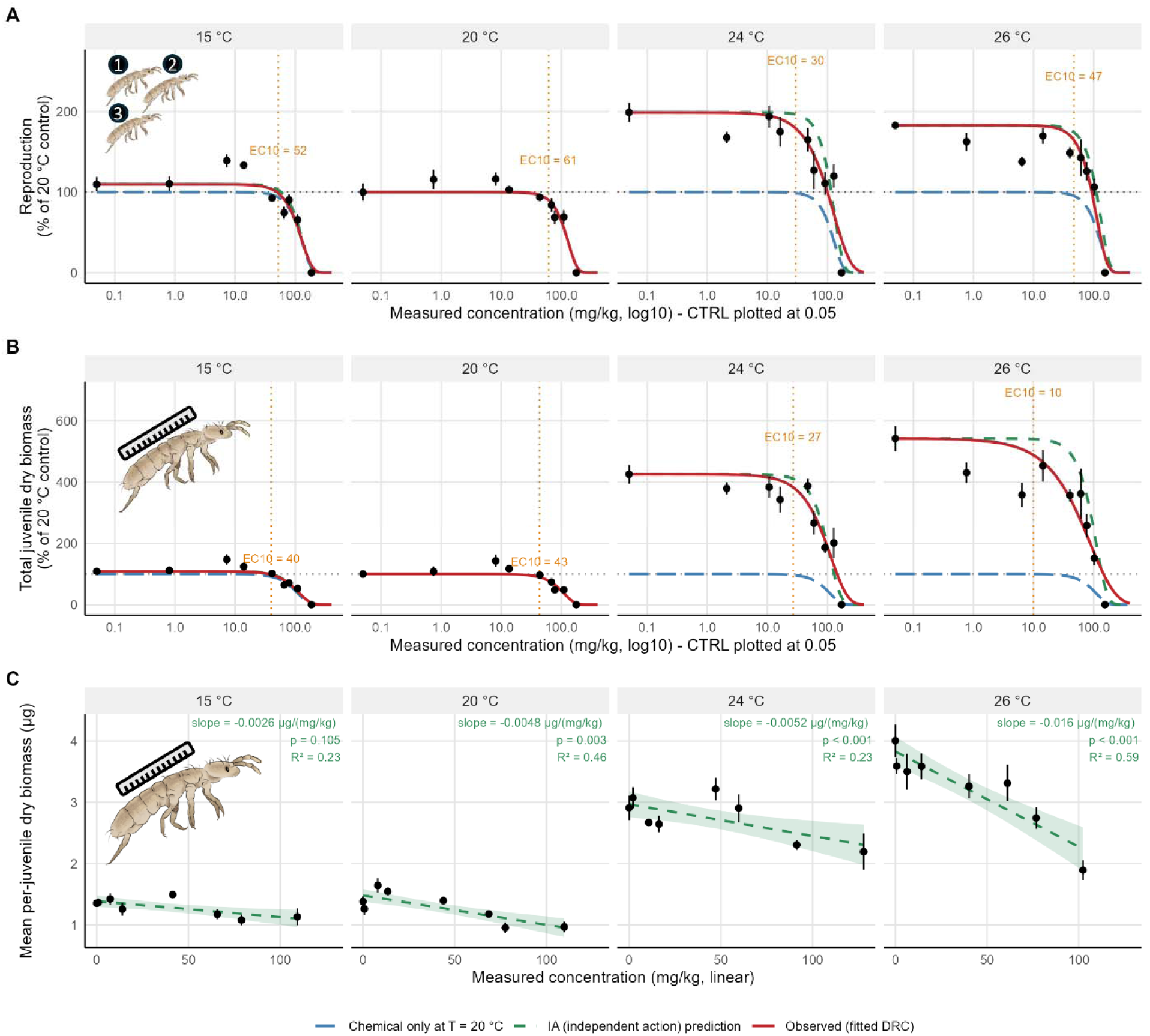
Effects of the mixture exposure on juvenile number and juvenile biomass of F. candida at four temperatures. (a) Juvenile number and (b) total juvenile dry biomass (fitted as % of the control of each temperature, shown as % of the 20 °C control) against the measured soil concentration (log scale; controls plotted at 0.05 mg kg^-1^), with Weibull fits (red) and EC_10_ (orange dotted lines; values in Table 1). Blue: pesticide effect at 20 °C; green: expected response under independent action (IA) of temperature and mixture. (c) Mean per-juvenile dry biomass against the measured soil concentration (linear scale) with linear regressions per temperature and 95 % confidence bands. Points: replicate means ± SE (n = 4 replicate vials per treatment, 5 for the controls). Juvenile body length: Figure SI.A.8.2.

Concentration addition, based on the single-compound curves at 20 °C, predicted the EC_10_ for juvenile number well at 20 °C (MDR 0.72; Table SI.A.7.1), confirming mostly additive effects among the five pesticides.^50^ Temperature, however, modulated the pesticide effect: at 24 °C, the EC□□ was 2.1-fold lower than at 20 °C (p = 0.026). This is close to the twofold deviation that mixture assessment commonly uses as the threshold for a relevant interaction, so such a shift would usually be considered negligible.^63^ At 26 °C, juvenile number did not indicate a temperature effect (p = 0.19); this only became visible in juvenile biomass reported in the section below. Thus, if only the standard endpoint of juvenile counts is considered we could deem that temperature does not affect this mixture’s risk.

### Juvenile biomass: strongest pesticide effect at 26 °C

Total juvenile biomass, which combines juvenile number and size, declined with mixture exposure concentration at all temperatures (Figure 2b; Table 1). The pesticide effect on biomass was significantly affected by high temperature at 26 °C, the biomass *EC_50_* was 1.5-fold lower than at 20 °C (62 vs 95 mg kg^-1^; p = 0.006), and the difference increased toward low effect levels: the biomass *EC_10_* (10 mg kg^-1^) was 4.3-fold lower than at 20 °C (43 mg kg^-1^; p = 0.012; Table SI.B.7; Figure SI.A.6.1). However, these effects were not observed in the other test temperatures where at (24 °C, and 15 °C biomass *EC_10_* values were not significantly different to the 20 °C biomass *EC_10_* (p = 0.28 and 0.77). Mean per-juvenile biomass declined linearly with concentration at 20, 24 and 26 °C (p ≤ 0.003; not significant at 15 °C, p = 0.1), 3.0–6.0-fold more steeply at 26 °C than at the other temperatures (concentration × temperature interaction, p < 0.001; Figure 2c; Tables SI.B.4, SI.B.8 and SI.B.9). As temperature alone increased the per-juvenile dry mass above 20 °C (control: 1.4 µg at 15 and 20 °C, 2.9 and 4.0 µg at 24 and 26 °C), the steeper decline with pesticide concentration at 26 °C shows an interaction between the two stressors at the level of juvenile biomass. Juvenile body length responded in the same way (SI.A.8).

From these results we show that use of body size as a metric revealed effects that traditional juvenile counts missed. Biomass-based *EC_10_* values were 23, 30, 9.6 and 79 % lower than count-based values at 15, 20, 24 and 26 °C, respectively (*EC_50_*: 11–37 %); this difference was significant at 20 °C (p = 0.028) and 26 °C (p = 0.001) but not at 15 °C (p = 0.054) and 24 °C (p = 0.28; Table SI.B.11). It was by far the largest at 26 °C, above the reproductive optimum temperature. A count-based *EC_10_* assumes a constant mass per juvenile, and this assumption fails most clearly under combined chemical and heat stress. At 26 °C, smaller juveniles accounted for 57 % of the biomass decline (95 % CI 52–64 %; concentration slope of ln(biomass) split into ln(number) and ln(mean mass); Table SI.B.12). The biomass *EC_10_* at 26 °C was 6.1-fold lower than the count-based *EC_10_* of a standard test at 20 °C (61 mg kg^-1^; 95 % CI of the ratio 3.3–24, p = 0.001; Table SI.B.13). Importantly, biomass is the ecologically relevant currency in soil food webs (predator nutrition, decomposition, microbial grazing) ^74,75^, and smaller juveniles indicate slower development and longer time to mature. For example, slower growth caused by exposure to the pesticide teflubenzuron delayed the first oviposition by about ten days in *F. candida* which led to much reduced population growth rate. ^53^ Whether the lower biomass at 26 °C reduces population growth should be tested in multi-generation tests or with population models, ideally with fluctuating temperatures (heat waves) and realistic application sequences, which would also show whether populations are able to recover from transient exposures.

Internal concentrations of pesticides explained little of the higher sensitivity to the pesticide exposure at 26 °C: the TK scaling factor, i.e. the toxic-unit-weighted change in BAF relative to 20 °C (SI.A.5), was 0.97, so no more of the mixture was taken up at 26 °C than at 20 °C, giving an expected biomass *EC_10_* of 44 mg kg^-1^ — 4.4-fold higher, i.e. far less toxic, than the 10 mg kg^-1^ actually observed (Table SI.A.7.1). This shows that internal concentrations alone explain little of the interactive effect of temperature and the mixture on juvenile biomass. A limitation is that the BAFs were measured in adults exposed to a single concentration (C4), whereas the effects were observed in juveniles across the whole concentration range. However, we cannot rule out that an increased energy demand of biotransformation plays a role. In this study, the stronger effect at 26°C therefore seems to arise inside the organism rather than from higher uptake. Both detoxifying the pesticides and coping with heat (e.g. producing heat shock proteins) cost energy,^71,76^ and together they may leave less energy for growth and development. ^29^

### Adults: growth depended on temperature but hardly on the pesticides

Adult dry mass was mainly governed by temperature and only weakly by concentration (temperature p < 0.001, concentration p = 0.008; Figure 3; Table SI.B.4). Control adults were smaller at higher temperatures, from 57 μg at 15 °C to 34 μg at 26 °C. Unlike all juvenile endpoints, there was no concentration × temperature interaction (p = 0.99), consistent with previous results. ^27^ From the start (4.7 μg), control adults gained 12-fold in dry mass at 15 °C, 9.5-fold at 20 °C and 7.2–7.8-fold at 24 and 26 °C. Corrected for test duration, the specific growth rate was highest at 20 °C (0.08 d^-1^), slightly lower at 24 °C (0.073 d^-1^; p = 0.15) and 26°C (0.070 d^-1^; p = 0.039) and lowest at 15 °C (0.059 d^-1^; p < 0.001; Tables SI.B.14 and SI.B.15). Net growth declined slightly with concentration (p = 0.002) without interaction (p = 0.59; Table SI.B.15). Adult survival decreased slightly with concentration, from 96 % in the controls to 86 % at C7 (mean over temperatures; p = 0.013), without interaction with temperature (p = 0.15); no adults survived at C8 (Table SI.A.8.1). The pesticides therefore affected adult growth and survival only slightly, and warming did not make the adults more sensitive. The stronger pesticide effects at higher temperatures appeared only in the offspring: in the number, size and biomass of the juveniles.^27^

**Figure 3.**
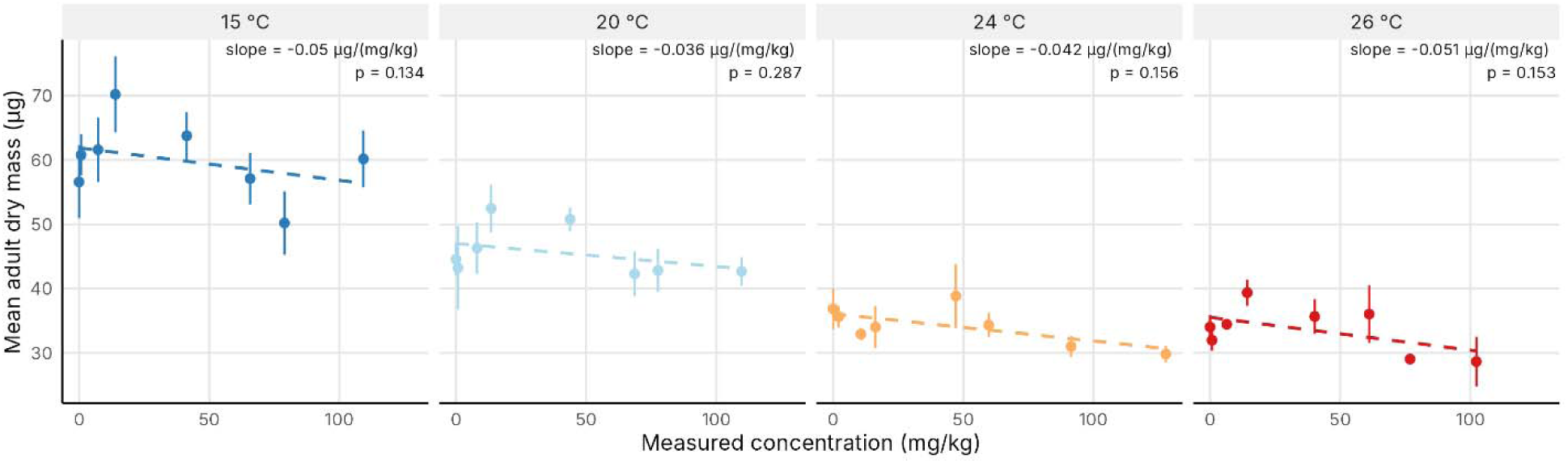
Mean per-adult dry mass of *F. candida* at the end of the test against the measured mixture concentration at four temperatures. Lines: linear regressions per temperature; points: replicate means ± SE (n = 4 replicate vials per treatment, 5 for the controls). Adult body length: Figure SI.A.8.2.

### Cohort structure: strongest reorganization at 26 °C

Decomposing the control juvenile length distributions into normal distributions (GMM, see Methods) identified two cohorts (egg batches) at 15 °C, three at 20 °C, four at 24 °C and three at 26 °C (Figure 4a; Tables SI.A.9.1 and SI.A.9.2). In physiological time, the tests lasted 24, 28, 45 and 52 days at 15, 20, 24 and 26 °C (SI.A.10), so more batches were expected at higher temperatures. The number of cohorts was highest at 24 °C, consistent with more frequent egg laying and faster development.^33,70^ At 26 °C, at the upper end of the thermal range for reproduction, we observed fewer cohorts and lower reproduction per physiological day than at 24°C (Table SI.A.10.1) which is consistent with less frequent and less synchronized egg laying, i.e. 26 °C was already mildly stressful for the controls. ^33,70^ Assuming that each cohort corresponds to one egg batch, the test duration per batch was 21, 9, 7 and 9 days at 15, 20, 24 and 26 °C (12, 9, 11 and 17 physiological days). At 24 and 26 °C, however, age at puberty (20 days at 20 °C, rescaled to about 12 and 11 days) falls within the 28-day test duration, so some of the youngest cohorts may reflect a second generation of juveniles rather than further egg batches of the original adults, and this calculation should be read with caution at these two temperatures.^70^ Because unhatched eggs and batches merged into one cohort are not counted, these values are upper estimates of the interval between egg batches, which is 5–7 days at 21°C under optimal food conditions. ^54,55^

**Figure 4.**
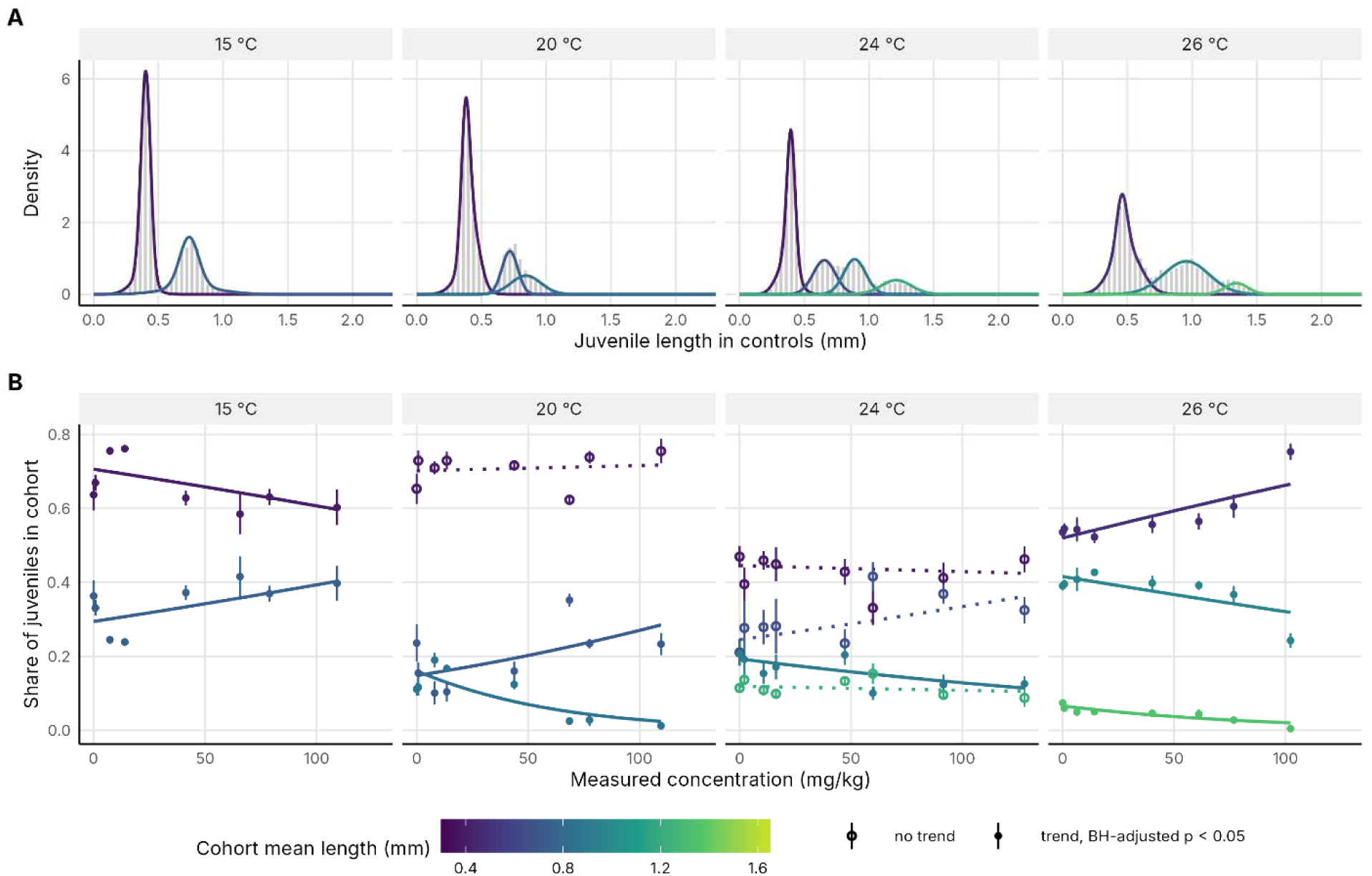
Cohort structure of the juveniles. **(a)** Length distribution of the control juveniles at each temperature with the Gaussian mixture components combined into reference cohorts (egg batches); colors indicate the cohort mean length. **(b)** Proportion of juveniles in each reference cohort per replicate (mean ± SE; n = 4 replicate vials per treatment, 5 for the controls) against the measured mixture concentration, with quasi-binomial GLM fits; solid lines and filled symbols: BH-adjusted p < 0.05.

Cohort composition changed significantly with concentration at all four temperatures (24 °C: p = 0.05; Table SI.A.9.4). The shift was strongest and most consistent at 26 °C, where younger cohorts gained at the expense of the two oldest (OR = 1.8 vs. 0.66 and 0.30; all p < 0.001); the same direction held more weakly at 20 and 24 °C, and non-monotonically at 15 °C (Table SI.A.9.3). The concentration-dependent shift from older (larger) to younger (smaller) cohorts could reflect reduced egg laying, higher mortality or slower growth among older juveniles, or developmental delay under the combined stress — since juvenile numbers reflect both egg-laying and post-hatching survival, these are not mutually exclusive. The increase in the youngest cohort, while juvenile numbers declined less than biomass, is consistent with such a delay. Because cohorts were assigned by length, the shift is not independent of the decline in mean length, but it shows that mainly the oldest and largest juveniles were affected. At 26 °C, the cohort shift appeared only above the biomass *EC_50_* (62 mg kg^-1^; Table SI.A.9.5), because cohort proportions are relative and a juvenile changes cohort only once it has fallen behind by a whole size class (juveniles at C1–C5 were only 4–7% shorter than in the control).

The effect of contaminants on Collembola juvenile size classes have been observed before when exposed to metals or biochar in soil. Crouau and Moïa observed fewer size modes in *F. candida* at high cadmium concentrations, Marks et al. fitted Gaussian curves to the length histograms of each treatment, and Min et al. fitted Gaussian mixtures to the juvenile body area of *Allonychiurus kimi* at each metal concentration. ^77–79^ In all three studies, the larger size classes declined with exposure, as observed here. Our approach differs in that the cohorts were defined once in the controls and used as reference for all concentrations. This kept the cohorts comparable between concentrations, which was not the case when the mixture was fitted separately at each concentration (the number and position of the components varied; Table SI.A.9.6), and it allowed the change in the cohort proportions to be tested with the replicate vials as units. The separate fits also showed that the older cohorts were smaller at the highest concentrations (e.g. 0.56 mm at C7 vs 0.76 mm in the control at 20 °C). Repeated sampling during the test would help separate these possibilities and detect such delays at lower concentrations.

### Environmental implications

Classic count-based *EC_10_* values according to OECD 232 shift with temperature (2.1-fold lower at 24 °C than at 20 °C) but still underestimate pesticide effects at elevated temperature in two ways: it overestimates the novel biomass-based threshold, which at 26°C was 79% lower, and it misses sub-lethal developmental effects such as reduced juvenile size, that are visible only in the size distribution. The endpoints responded most strongly at different temperatures, and for different reasons. Juvenile numbers were most affected at 24 °C, where higher internal exposure and the longer physiological test duration may both contribute to the lower *EC_10_*. Size and biomass, in contrast, were most affected at 26 °C, above the reproductive optimum, where neither internal exposure nor physiological time could fully explain the stronger effect (SI.A.10), which we instead hypothesize is due to the energetic cost of maintaining homeostasis under combined heat and chemical stress.^29,71,76,80,81^ Each endpoint adds information that the previous one cannot provide, and together they show multi-stressor interactions that the standard OECD 232 test does not capture. ^82^

European upper soil temperatures exceeding 20 °C are common, reaching more than 31 °C in summer months,^83^ which is at the upper permissive range for *F. candida*. ^35,84^ Where temperatures exceed 31 °C, pollution and non-permissive heat stress interact in a different fashion. ^35,81^ For regulatory thresholds, this means that a temperature-blind *EC_10_* can miss a substantial part of the effect, here by a factor of 6.1. Warming could be accounted for by testing the soil temperature relevant for the region of use, or by deriving temperature-specific assessment factors from tests at several temperatures. Whether a factor of similar size applies to other mixtures, species and soils remains to be tested, and population models could link the biomass endpoint to population growth.

Adding total juvenile biomass and the cohort decomposition to OECD 232 is feasible, as the COLLEMBOT AI pipeline ^56^ used here provides per-individual sizes at almost no extra cost once the flotation images are taken. In contrast to a recent approach in which the extracted animals are counted manually, transferred onto plaster–charcoal substrate and the images are cleaned manually before analysis ^79^, COLLEMBOT analyzes the photographs of the OECD 232 flotation directly, so that sizes are obtained without additional handling of the animals. We recommend re-evaluating the regulatory framework with biomass-based *EC_10_* values for warmer climate scenarios, in line with the shift toward multi-stressor risk assessment called for by various authors ^82^ and demonstrated for soil arthropods. ^27^

## ASSOCIATED CONTENT

### Supporting Information

SI.A (DOCX): additional methods (soil water potential, soil temperature, test validity, chemical analysis and exposure concentrations, toxicokinetics and biotransformation products, concentration–response modeling, mixture prediction, body size models including body length and the antenna correction of the COLLEMBOT lengths, and cohort models), supporting tables and figures. SI.B (XLSX): large supporting tables, per-vial effect data (Table SI.B.3), per-sample body residues of the parents and TPs (Table SI.B.16) and the manual antenna measurements (Table SI.B.18). COLLEMBOT was used on Huggingface: https://huggingface.co/spaces/MichaWehrli/COLLEMBOT.

## AUTHOR INFORMATION

### Notes

The authors declare no competing financial interest.

## ACKNOWLEDGMENTS

We thank Dominik Züger and Letizia Spera for their help in the laboratory, Marion Junghans for her comments to the manuscript, the mass spectrometry facility at Eawag for the opportunity to measure our samples, and Johanne Græsborg Honoré for designing the Illustrations. Claude (Anthropic) was used in September–December 2026 to review and restructure the R analysis scripts, to check the statistical analyses and to edit the manuscript for language. All outputs were checked by the authors, who take full responsibility for the content.

