## Supplementary material for "The next generation pays: Elevated soil temperature amplifies the effects of five formulated pesticides in mixture on offspring size and biomass in *Folsomia candida*": SI.A

*Corresponding author: Micha.Wehrli@eawag.ch

### SI.A Supplementary Material

Large supporting tables, the per-vial effect data and the per-sample body residues are provided in the Excel file SI.B (Tables SI.B.1–SI.B.21; sheet overview and captions in its Metadata sheet). Tables and figures are numbered in the order of their first citation in the main text. All analyses were run in R 4.4.2 with the scripts deposited with the data.

#### SI.A.1 Soil water potential

The four soil water potentials (SWP; −5, −10, −20 and −40 kPa) were set via the gravimetric water content of LUFA 2.2 soil (Züger, 2026). The gravimetric soil moisture measured in the toxicokinetic (TK) vials was 24, 17, 13 and 11 % at −5, −10, −20 and −40 kPa, corresponding to actual soil water potentials of −4.70, −7.96, −18.4 and −36.8 kPa (water contents for exactly −5, −10, −20 and −40 kPa: 22.8, 15.6, 12.7 and 10.8 %) and to 54.3, 38.5, 29.4 and 24.9 % of the water holding capacity (WHC; 44.2 g water per 100 g dry soil). ^1^

#### SI.A.2 Soil temperature

Soil temperature was logged with Tinytag data loggers (Gemini Data Loggers, UK) in each climate chamber over the full test duration (Table SI.A.2.1). Mean soil temperatures were 15.1, 20.1, 24.3 and 25.5 °C; 68–98 % of all readings were within ± 0.5 °C of the logger mean.

Supplementary Table SI.A.2.1: Soil temperature logged in the climate chambers (full record minus start-up).

| **Nominal (°C)** | **Mean ± SD (°C)** | **Min–max (°C)** | **% within ± 0.5 °C** | **% within ± 1 °C** | **Days logged** | **Exposure (days)** |
| --- | --- | --- | --- | --- | --- | --- |
| 15 | 15.1 ± 0.23 | 13.9–15.8 | 98 | 100 | 56 | 42 |
| 20 | 20.1 ± 0.29 | 19.6–20.8 | 91 | 100 | 31 | 28 |
| 24 | 24.3 ± 0.21 | 22.4–24.9 | 87 | 100 | 32 | 28 |
| 26 | 25.5 ± 0.36 | 24.1–27.8 | 68 | 82 | 31 | 28 |

#### SI.A.3 Test validity and treatment means

Supplementary Table SI.A.3.1: OECD 232 validity criteria of the controls (−5 kPa) per temperature. Criteria: mean ≥ 100 juveniles per control vial, CV ≤ 30 %, adult mortality ≤ 20 %.

| **T (°C)** | **Control juveniles (mean ± SE)** | **CV (%)** | **Adult survival (%)** | **Valid** |
| --- | --- | --- | --- | --- |
| 15 | 682 ± 57 | 18.6 | 92 | yes |
| 20 | 622 ± 67 | 23.9 | 98 | yes |
| 24 | 1238 ± 73 | 13.3 | 94 | yes |
| 26 | 1138 ± 18 | 3.6 | 100 | yes |
| 15–26 | drier SWP (−10, −20, −40 kPa) | – | – | no |

Supplementary Table SI.A.3.2: Absolute numbers of Folsomia candida per treatment (mean ± SE of juveniles and adults per vial; n = 4, controls n = 5). C8: no adults and no juveniles. Per-vial data are given in Table SI.B.3.

| **Level** | **15 °C juveniles** | **20 °C juveniles** | **24 °C juveniles** | **26 °C juveniles** | **15 °C adults** | **20 °C adults** | **24 °C adults** | **26 °C adults** |
| --- | --- | --- | --- | --- | --- | --- | --- | --- |
| CTRL | 682 ± 57 | 622 ± 67 | 1238 ± 73 | 1138 ± 18 | 9.2 ± 0.4 | 9.8 ± 0.2 | 9.4 ± 0.4 | 10.0 ± 0.0 |
| C1 | 687 ± 58 | 720 ± 74 | 1043 ± 44 | 1012 ± 71 | 9.0 ± 0.4 | 9.3 ± 0.3 | 9.8 ± 0.3 | 9.0 ± 0.6 |
| C2 | 865 ± 50 | 723 ± 52 | 1206 ± 86 | 857 ± 37 | 9.3 ± 0.3 | 9.8 ± 0.3 | 9.5 ± 0.3 | 8.3 ± 0.3 |
| C3 | 830 ± 23 | 640 ± 28 | 1089 ± 115 | 1056 ± 60 | 9.3 ± 0.5 | 10.3 ± 0.2 | 9.3 ± 0.5 | 7.5 ± 0.9 |
| C4 | 575 ± 27 | 582 ± 26 | 1026 ± 92 | 926 ± 45 | 8.5 ± 0.5 | 9.0 ± 0.4 | 8.5 ± 0.5 | 8.5 ± 0.3 |
| C5 | 463 ± 47 | 523 ± 53 | 791 ± 146 | 888 ± 141 | 8.0 ± 0.0 | 9.0 ± 0.8 | 9.3 ± 0.8 | 7.5 ± 0.5 |
| C6 | 561 ± 44 | 426 ± 53 | 690 ± 89 | 783 ± 72 | 10.0 ± 0.0 | 9.0 ± 0.7 | 9.0 ± 0.4 | 9.8 ± 0.3 |
| C7 | 408 ± 44 | 430 ± 54 | 746 ± 90 | 661 ± 65 | 7.5 ± 0.5 | 8.5 ± 0.5 | 9.0 ± 0.7 | 9.5 ± 0.5 |
| C8 | 0 ± 0 | 0 ± 0 | 0 ± 0 | 0 ± 0 | 0.0 ± 0.0 | 0.0 ± 0.0 | 0.0 ± 0.0 | 0.0 ± 0.0 |

#### SI.A.4 Extraction and quantification of pesticide residues

All extractions and measurements are done according to a previously published method and follow those protocols strictly, below is a description taken from these previous publications.^1^

##### Test substances

The active substances, formulated products (with LOT numbers), physicochemical properties, modes of action and co-formulants are summarized in Table SI.A.4.1. The toxicity of the five formulated products and of the two mixtures tested in the previous study is given in Table SI.A.4.2, and the equitoxic EC_10_ ratio of the mixture in Table SI.A.4.3.

Supplementary Table SI.A.4.1: Physicochemical properties, modes of action and co-formulants of the five pesticide formulations. Data from the Pesticide Properties DataBase (PPDB ^2^), the safety data sheets and registration documents of the formulations and the cited studies. BAF_aquatic_; DT_50_: aquatic bioaccumulation factor and its DT_50_ as given in the PPDB.

| **Compound Class** | **Compound/Formulation** | **Structure** | **Characteristics** | | **Source** |
| --- | --- | --- | --- | --- | --- |
| Herbicides | Clomazone  Cargon®S | 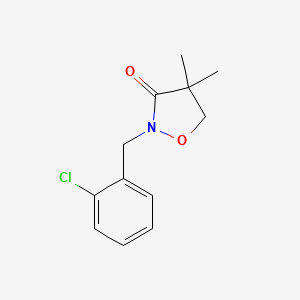 | Formula | C₁₂H₁₄ClNO₂ | ^2^ |
|  |  |  | Exact mass | 239.7 |  |
|  |  |  | pKA | Not applicable |  |
|  |  |  | Log P (pH 7) | 2.58 |  |
|  |  |  | DT50 | 9.7-138 days |  |
|  |  |  | Mode of Action  (Target) | Inhibiting 1-deoxy-D-xylulose 5-phosphate synthase (DXS). Causes disruption of chlorophyll and carotenes synthesis causing chlorosis of the target plants and death due to energy depletion. |  |
|  |  |  | Mode of Action  (Non-Target) | Inhibits embryonic development, and different formulation types significantly affected toxicity manifestations. Disrupts energy metabolism and ATP synthase in mitochondria. Hematotoxicity, Oxidative stress | ^3,3–5^ |
|  |  |  | BAFaquatic  DT50(d) | 40  1 | ^2^ |
|  |  |  | Co-formulants | ≥25 - < 30% Clomazone CAS: 81777-89-1  ≥1 - ≤10% Natriumnitrat CAS:7631-99-4  ≥1 - ≤10% Calciumchlorid CAS: 10043-52-4 | ^6^ |
|  |  |  | Formula | C₁₀H₁₀N₄O | ^2^ |
|  | Metamitron  Sugaro®Gold  (LOT: 2302032535) | 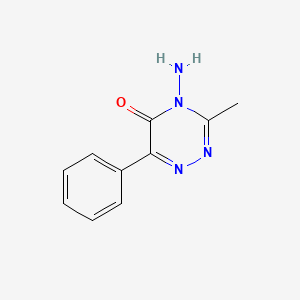 | Exact mass | 202.21 | ^2^  ^2,7,8^ |
|  |  |  | pKA | Not applicable |  |
|  |  |  | Log P (pH 7) | 0.85 |  |
|  |  |  | DT50 | 2.2-44.5 days |  |
|  |  |  | Mode of Action  (Target) | Binds to serine 264 on the D1 protein, blocking photosynthetic electron transport.  Selective, systemic, absorbed mainly by roots and translocated. Inhibits photosynthesis (photosystem II). |  |
|  |  |  | Mode of Action  (Non-Target) | Not Applicable |  |
|  |  |  | BAFaquatic  DT50(d) | 75  1 |  |
|  |  |  | Co-formulants | >= 50 - < 70% Metamitron (ISO) CAS: 41394-05-2  >= 0,25 - < 1% Alcohols, C12-14, ethoxylated CAS:  68439-50-9  >= 0,025 - < 0,036% 1,2-Benzisothiazol-3(2H)-on CAS: 2634-33-5 |  |
|  |  |  |  |  | ^9^ |

| **Compound Class** | **Compound/Formulation** | **Structure** | **Characteristics** | | **Source** |
| --- | --- | --- | --- | --- | --- |
| Fungicides | Fludioxonil  Maxim®100FS  (LOT: POR3K63216) | 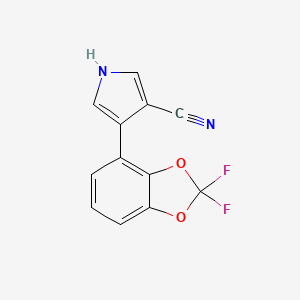 | Formula | C₁₂H₆F₂N₂O₂ | ^2^ |
|  |  |  | Exact mass | 248.19 |  |
|  |  |  | pKA | 0, 14.1 |  |
|  |  |  | Log P (pH 7) | 4.12 |  |
|  |  |  | DT50 | 156.6-513.8 days |  |
|  |  |  | Mode of Action  (Target) | Non-systemic with long residual activity. Inhibits transport-associated phosphorylation of glucose, reducing mycelial growth. Osmotic signal transduction. |  |
|  |  |  | Mode of Action  (Non-Target) | Oxidative Stress, Disrupting Cellular Homeostasis | ^10,11^ |
|  |  |  | BAFaquatic  DT50(d) | 366  0.6 | ^2^ |
|  |  |  | Co-formulants | >= 2.5 - < 10% Fludioxonil (ISO) CAS: 131341-86-1  >= 1 - < 2.5% Poly(oxy-1,2-ethanediyl), α-[tris(1-phenylethyl)phenyl]-ω-hydroxy- CAS: 99734-09-5  >= 0.025 - < 0.05% 1,2-benzisothiazol-3(2H)-one CAS: 2634-33-5  >= 1 - < 10% propane-1,2-diol CAS: 57-55-6 | ^12^ |
|  |  |  | Formula | C₁₉H₁₇Cl₂N₃O₃ | ^2^ |
|  | Difenoconazole  Slick®  (LOT: 1H1/YO,35/S/22  F/BVT 2671204/DI) | 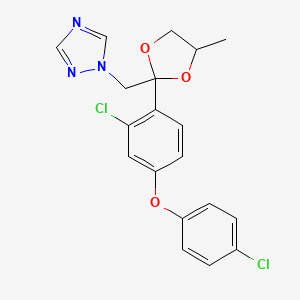 | Exact mass | 406.26 | ^2^  ^13^ |
|  |  |  | pKA | 1.07, Strong acid |  |
|  |  |  | Log P (pH 7) | 4.36 |  |
|  |  |  | DT50 | 53 - 456 days |  |
|  |  |  | Mode of Action  (Target) | Systemic with preventative and curative action. Disrupts membrane function - inhibition of demethylation during ergosterol synthesis by blocking the enzyme 14α-demethylase (CYP51) |  |
|  |  |  | Mode of Action  (Non-Target) | Oxidative Stress, Disrupting Cellular Homeostasis |  |
|  |  |  | BAFaquatic  DT50 (d) | 330  1.0 | ^2^ |
|  |  |  | Co-formulants | >= 50 - < 70% hydrocarbons, C10-C13, aromatics, CAS: NA  >= 20-<25% Difenoconazole (ISO), CAS :  119446-68-3  >= 3 - < 10% calcium bis(dodecylbenzenesulphonate), branched CAS: 78-83-1  >= 2.5 - < 10% alcohols, C16-18 and C18-unsatd., ethoxylated CAS: 78-83-1  >= 1 - < 3% 2-methylpropan-1-ol CAS:78-83-1  >= 0.25 - < 1% naphthalene CAS: 91-20-3  >= 0.1 - < 0.25% Toluene CAS: 108-88-3 | ^14^ |

| **Compound Class** | **Compound/Formulation** | **Structure** | **Characteristics** | | **Source** |
| --- | --- | --- | --- | --- | --- |
| Insecticides | Pirimicarb  Pirimor®  (LOT: SOL0j0249A) | 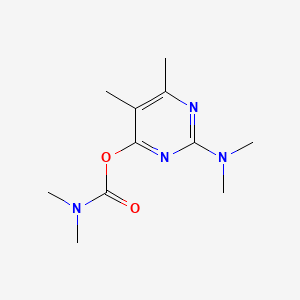 | Formula | C₁₁H₁₈N₄O₂ | ^2^ |
|  |  |  | Exact mass | 238.29 |  |
|  |  |  | pKA | 4.4, Weak base |  |
|  |  |  | Log P (pH 7) | 1.7 |  |
|  |  |  | DT50 | 156.6-513.8 days |  |
|  |  |  | Mode of Action  (Target) | Selective, systemic with contact, stomach and respiratory action. Acetylcholinesterase (AChE) inhibitor. |  |
|  |  |  | Mode of Action  (Non-Target) | AChE Inhibition |  |
|  |  |  | BAFaquatic  BAFaquatic  DT50 | 24  1.5-1.7  NA | ^2,15^ |
|  |  |  | Co-formulants  50% Pirimicarb CAS: 23103-98-2  25-35% Talkum CAS: 14807-96-6  1-5% Dioctylnatriumsulfosuccinat CAS: 577-11-7 | | ^16^ |

Supplementary Table SI.A.4.2: Toxicity of the five formulated products and of the two fixed-ratio mixtures tested in the previous study (EC_10mix_: equitoxic EC_10_ ratio, the ratio used in the present study; PECmix: ratio of the predicted environmental concentrations) to Folsomia candida (Wehrli et al., 2026).^1^ LC_10_/LC_50_ (adult mortality) and EC_10_/EC_50_ (reproduction) after 28 days in LUFA 2.2 soil (OECD 232), from two-parameter Weibull models fitted to the data of the previous study; 1 slope (b) and inflection point (e) are the model parameters. Effect concentrations in mg kg^-1^ dry soil (mixtures: total mixture concentration as in the previous study) with 95 % confidence intervals in parentheses and standard errors. Formulated products are given in parentheses. NaN: the confidence interval could not be estimated. The single-substance EC_10_ values define the mixture ratio (Table SI.A.4.3).

| **Substance** | **Effect** | **Slope (*b*)** | **Inflection point (*e*)** | **LC_x_ / EC_x_**  **(mg kg^-1^_dw soil_)** | **Std. Error**  **(mg kg^-1^_dw soil_)** |
| --- | --- | --- | --- | --- | --- |
| Clomazone  (Cargon®S) | LC_10_ | 4.2 | 220 | 130  (102-159) | 14 |
|  | LC_50_ |  |  | 202  (167-238) | 18 |
| Metamitron  (Sugaro®Gold) | LC_10_ | 1.6 | 14416 | 3470  (NaN-NaN) | NaN |
|  | LC_50_ |  |  | 11431  (NaN-NaN) | NaN |
| Fludioxonil  (Maxim® 100FS) | LC_10_ | 0.76 | 747.1 | 39  (0-85) | 23 |
|  | LC_50_ |  |  | 462  (0-1209) | 371 |
| Difenoconazole  (Slick®) | LC_10_ | 3.9 | 27.4 | 15  (12-19) | 2 |
|  | LC_50_ |  |  | 25  (23-27) | 1 |
| Pirimicarb  (Pirimor®) | LC_10_ | 7 | 11.5 | 8  (6-10) | 1 |
|  | LC_50_ |  |  | 11  (10-12) | 0 |
| Clomazone  (Cargon®S) | EC_10_ | 34 | 109.8 | 103  (100-106) | 2 |
|  | EC_50_ |  |  | 109  (108-110) | 0 |
| Metamitron  (Sugaro®Gold) | EC_10_ | 2.9 | 133.3 | 61  (37-86) | 12 |
|  | EC_50_ |  |  | 118  (77-158) | 20 |
| Fludioxonil  (Maxim® 100FS) | EC_10_ | 0.77 | 681.6 | 36  (0-79) | 21 |
|  | EC_50_ |  |  | 423  (0-1022) | 297 |
| Difenoconazole  (Slick®) | EC_10_ | 2.4 | 22.2 | 9  (6-11) | 1 |
|  | EC_50_ |  |  | 19  (17-21) | 1 |
| Pirimicarb  (Pirimor®) | EC_10_ | 16.8 | 11.4 | 10  (7-13) | 2 |
|  | EC_50_ |  |  | 11  (10-12) | 1 |
| EC_10Mix_ | LC_10_ | 4.59 | 150 | 92 | 11 |
|  |  |  |  | (70-114) |  |
|  | LC_50_ |  |  | 139 | 6 |
|  |  |  |  | (126-151) |  |
| PEC_Mix_ | LC_10_ | 8.1 | 108 | 81 | 9 |
|  |  |  |  | (64-99) |  |
|  | LC_50_ |  |  | 103 | 3 |
|  |  |  |  | (96-110) |  |
| EC_10Mix_ | EC_10_ | 4 | 88 | 50 | 6 |
|  |  |  |  | (39-62) |  |
|  | EC_50_ |  |  | 80 | 3 |
|  |  |  |  | (74-87) |  |
| PEC_Mix_ | EC_10_ | 3.8 | 84 | 46 | 5 |
|  |  |  |  | (37-56) |  |
|  | EC_50_ |  |  | 76 | 3 |
|  |  |  |  | (70-81) |  |

Supplementary Table SI.A.4.3: Equitoxic EC_10_ ratio of the mixture: single-substance EC_10_ values of the previous study, design fractions and measured fractions. The mixture was designed with an equitoxic EC_10_ ratio: the fraction of each active substance is its single-substance EC_10_ for reproduction (Table SI.A.4.2; previous study 1) divided by the sum of the five EC_10_ values, so that all five substances contribute the same number of toxic units. Measured fractions: previous study, actual measured ratio of the EC_10_ mixture (Wehrli et al., 2026, Table 1); present study, mean share of each substance in the measured sum at C4–C8 (range over the four temperatures; Table SI.B.17).

| **Substance (formulated product)** | **Pesticide class** | **Single-substance EC10 (mg kg**^-1^ **dry soil)** | **Design fraction (equitoxic EC10 ratio)** | **Measured fraction, previous study** | **Measured fraction, present study (C4–C8)** |
| --- | --- | --- | --- | --- | --- |
| Difenoconazole  (Slick®) | Fungicide | 8.5 | 0.039 | 0.04 | 0.033–0.035 |
| Fludioxonil  (Maxim® 100FS) | Fungicide | 36.5 | 0.166 | 0.16 | 0.18–0.19 |
| Metamitron  (Sugaro® Gold) | Herbicide | 61.4 | 0.280 | 0.28 | 0.38–0.41 |
| Clomazone  (Cargon® S) | Herbicide | 102.7 | 0.469 | 0.46 | 0.35–0.38 |
| Pirimicarb  (Pirimor®) | Insecticide | 10.0 | 0.046 | 0.05 | 0.017–0.024 |

##### Chemicals and standards

All solvents were of analytical grade. Methanol (MeOH) and acetonitrile (ACN; both LC-MS grade) were purchased from Fisher Chemical, formic acid from Merck (Darmstadt, Germany), analytical standards from Sigma-Aldrich and isotope-labelled internal standards (ISTD) from TRC (Canada). Nanopure water was taken from a laboratory water system (Barnstead Nanopure, Thermo Scientific, San Jose, USA).

Stock solutions of the analytical standards and of the ISTD (10 mg L^-1^) were prepared gravimetrically in ethanol. The ISTD stock was diluted 100-fold to a working solution of 0.1 mg L^-1^L^-1^, of which 40 µL were added to all extracts and calibration standards. Five working solutions of the analytical standards (1, 0.1, 0.01, 0.001 and 0.0001 mg L^-1^) were prepared by serial tenfold dilution in 80 % nanopure water and 20 % ethanol. From these, 15 calibration standards (0.5–50,000 ng L^-1^; 1040 µL in 20 % ACN and 80 % nanopure water, including 40 µL ISTD mix) were prepared fresh for each run. All stock, working and standard solutions were stored at −20 °C.

##### Extraction of soil and collembolans

Collembolans (pooled samples of 40 adults, weighed as described in the main text) were extracted by liquid extraction. After addition of 500 µL ACN and a Lysing Matrix S (3.175 mm; MP Biomedicals, Solon, OH, USA), samples were homogenized for 1 min at 30 Hz (TissueLyser II, Qiagen, Hilden, Germany), ultrasonicated at 60 °C for 45 min (Elmasonic S30 H, 720 W; Elma) and centrifuged at 16,602 × g for 10 min, and the supernatant was transferred to an amber glass vial (1.5 mL). Ultrasonication and centrifugation were repeated with another 500 µL ACN, and the combined supernatants were stored at −20 °C. Before analysis, 500 µL of the combined supernatant were spiked with 40 µL ISTD mix, evaporated under nitrogen in a water bath at 30 °C (TurboVap LV, Biotage, Charlotte, NC, USA), reconstituted in 200 µL of 80 % nanopure water and 20 % ACN, vortex-mixed and transferred to an insert for LC-MS/MS analysis.

Soil was extracted with a modified QuEChERS method that maintains the salt-to-solvent ratios of Rösch et al. (2023).^17^ One gram of homogenized soil (stored at −20 °C) was weighed into a 15 mL tube, and nanopure water was added to a total volume of 1 mL. Samples were vortexed (< 10 s) and shaken on a plate shaker for 10 min, and acidified ACN (2.5 % formic acid) was added. Samples were vortexed again (< 10 s), vented, shaken for 15 min and sonicated (Elmasonic S30 H, 720 W). Then 1 g of QuEChERS AOAC extraction salt (Thermo Scientific; 0.8 g magnesium sulphate and 0.2 g sodium acetate) was added, and samples were vortexed for 1 min, shaken for 15 min, sonicated for 10 min and centrifuged for 4 min at 1,788 × g and 4 °C. 200 µL of the supernatant were transferred to amber LC vials and stored at −20 °C. Before analysis, the extracts were diluted 100–10,000-fold with nanopure water to fall within the calibrated range (0.5–50,000 ng L^-1^), and 40 µL ISTD mix were added.

##### LC-MS/MS analysis

Samples were analyzed on a triple-quadrupole LC-MS/MS system (Agilent 6495 LC/TQ) with an electrospray ionization (ESI) interface (Jet Stream Technology). 50 µL of extract were injected onto a heated (30 °C) Acquity UPLC® HSS T3 column (100 Å, 1.8 µm, 3.0 × 50 mm; Waters) with an Acquity UPLC® HSS T3 VanGuard precolumn (100 Å, 1.8 µm, 2.1 × 5 mm; Waters). The analytes were eluted at 0.5 mL min^-1^ with nanopure water (A) and MeOH (B), both with 0.1 % formic acid (Table SI.A.4.4), and detected in positive and negative ESI mode with multiple reaction monitoring (MRM). Source and ion funnel parameters are given in Tables SI.A.4.5 and SI.A.4.6, the quantifier transitions, ISTD, calibration standards and retention times in Table SI.A.4.7, and all monitored transitions with their acquisition parameters in Table SI.B.20. Recoveries and LOQs of this study are given in Table SI.A.4.8. Concentrations were recovery-corrected when recoveries deviated by more than 20 % from the spiked concentration.

Supplementary Table SI.A.4.4: LC gradient: flow and proportion of eluent A (nanopure water) and B (MeOH), both with 0.1 % formic acid. From 20 % B, the proportion of B was increased linearly to 95 % at 8.5 min, held until 10.5 min and returned to the initial conditions at 11.0 min to re-equilibrate the column (total flow 0.5 mL min^-1^).

| **Time (min)** | **A (µL min**^-1^**)** | **A (%)** | **B (µL min**^-1^**)** | **B (%)** | **Max. pressure (bar)** |
| --- | --- | --- | --- | --- | --- |
| 0.5 | 400 | 80 | 100 | 20 | 800 |
| 8.5 | 25 | 5 | 475 | 95 | 800 |
| 10.5 | 25 | 5 | 475 | 95 | 800 |
| 11.0 | 400 | 80 | 100 | 20 | 800 |

Supplementary Table SI.A.4.5: ESI source parameters in positive and negative mode. The settings were identical in both polarities except for the capillary voltage.

| **Parameter** | **Positive mode** | **Negative mode** |
| --- | --- | --- |
| Gas temperature (°C) | 250 | 250 |
| Gas flow (L min^-1^) | 15 | 15 |
| Nebulizer (psi) | 25 | 25 |
| Sheath gas temperature (°C) | 325 | 325 |
| Sheath gas flow (L min^-1^) | 12 | 12 |
| Capillary (V) | 3500 | 3000 |
| Nozzle voltage (V) | 1500 | 1500 |

Supplementary Table SI.A.4.6: Ion funnel radiofrequency (RF) settings in positive and negative mode.

| **Parameter** | **Positive mode** | **Negative mode** |
| --- | --- | --- |
| High-pressure RF | 200 | 90 |
| Low-pressure RF | 100 | 60 |

Supplementary Table SI.A.4.7: Analytes and internal standards (ISTD): quantifier transition, precursor ion, ISTD, calibration standard and retention time (RT). TPs without their own standard were semi-quantified with the calibration standard given. *Difenoconazole-alcohol: the quantifier transition (350.1 → 253) interfered with another compound and was replaced by the qualifier transition. All monitored transitions: Table SI.B.20; LOQs and recoveries of this study: Table SI.A.4.8.

| **Compound** | **Quantifier transition (m/z)** | **Precursor ion** | **Type** | **ISTD** | **Calibration standard** | **RT (min)** |
| --- | --- | --- | --- | --- | --- | --- |
| Clomazone | 240.1 → 124.9 | [M+H]⁺ | Target | Clomazone-D4 | Clomazone | 7 |
| aromatic-hydroxy-Clomazone | 256.1 → 125.0 | [M+H]⁺ | Target | Clomazone-D4 | aromatic-hydroxy-Clomazone | 6 |
| 4’,5-dihydroxy Clomazone | 272.1 → 140.0 | [M+H]⁺ | Target | Clomazone-D4 | aromatic-hydroxy-Clomazone | 5.7 |
| Clomazone-D4 | 244.11 → 129 | [M+H]⁺ | ISTD |  | – | 7 |
| Difenoconazole | 406.1 → 250.9 | [M+H]⁺ | Target | Difenoconazole-D4 | Difenoconazole | 8.6 |
| CGA-205374 (Difenoconazole-ketone) | 348.0 → 251.0 | [M+H]⁺ | Target | Difenoconazole-D4 | CGA-205374 (Difenoconazole-ketone) | 7.8 |
| Difenoconazole-alcohol (CGA-205375) | 350.1 → 70.1* | [M+H]⁺ | Target | Difenoconazole-D4 | Difenoconazole-alcohol (CGA-205375) | 7.9 |
| Difenoconazole-D4 | 410.1 → 192 | [M+H]⁺ | ISTD |  | – | 8.6 |
| Fludioxonil | 247 → 179.9 | [M−H]⁻ | Target | Fludioxonil-^13^C_3_ | Fludioxonil | 7.3 |
| Fludioxonil-CGA-339833 | 313.0 → 248.9 | [M−H]⁻ | Target | Fludioxonil-^13^C_3_ | Fludioxonil-CGA-339833 | 4.8 |
| Fludioxonil-CGA-192155 | 201.0 → 91.0 | [M−H]⁻ | Target | Fludioxonil-^13^C_3_ | Fludioxonil-CGA-192155 | 6.1 |
| Fludioxonil-^13^C_3_ | 250 → 182.9 | [M−H]⁻ | ISTD |  | – | 7.4 |
| Metamitron | 203.1 → 175.1 | [M+H]⁺ | Target | Metamitron-D5 | Metamitron | 3.8 |
| hydroxymethyl-Metamitron | 219.1 → 104.0 | [M+H]⁺ | Target | Metamitron-D5 | Metamitron | 3 |
| Metamitron-D5 | 208.1 → 180.1 | [M+H]⁺ | ISTD |  | – | 3.8 |
| Metamitron-desamino | 188.1 → 77.1 | [M+H]⁺ | Target | Metamitron-D5 | Metamitron-desamino | 3.9 |
| Pirimicarb | 239.2 → 72.1 | [M+H]⁺ | Target | Pirimicarb-D6 | Pirimicarb | 3.8 |
| Pirimicarb-desmethyl | 225.1 → 72.1 | [M+H]⁺ | Target | Pirimicarb-D6 | Pirimicarb-desmethyl | 3.9 |
| Pirimicarb-desmethyl-formamido | 253.1 → 72.1 | [M+H]⁺ | Target | Pirimicarb-D6 | Pirimicarb-desmethyl-formamido | 5.7 |
| Pirimicarb-desamido | 168.1 → 98.2 | [M+H]⁺ | Target | Pirimicarb-D6 | Pirimicarb | 2.7 |
| Pirimicarb-hydroxy | 255.1 → 198.1 | [M+H]⁺ | Target | Pirimicarb-D6 | Pirimicarb | 4.6 |
| Pirimicarb-D6 | 245.2 → 78.1 | [M+H]⁺ | ISTD |  | – | 3.8 |

Supplementary Table SI.A.4.8: Analytical quality control: recoveries (%) and limits of quantification (LOQ, µg L-1 in extract) in soil and collembolans, number of samples and samples below LOQ. The LOQ in soil and tissue units (median of the samples) depends on the dilution and mass of each sample (soil range, e.g. clomazone 0.010–3.9 mg kg^-1^ dw; tissue range, e.g. clomazone 0.017–0.11 mg kg^-1^ ww).

| **Compound** | **Soil recovery (%)** | **Soil LOQ (µg L**^-1^**; mg kg**^-1^ **dw)** | **Soil samples (n)** | **Spiked soil < LOQ** | **Collembolan recovery (%)** | **Collembolan LOQ (µg L**^-1^**; mg kg**^-1^ **ww)** | **Collembolan samples (n)** |
| --- | --- | --- | --- | --- | --- | --- | --- |
| Clomazone | 99 | 1; 1.1 | 75 | 1 | 86 | 0.5; 0.034 | 96 |
| Difenoconazole | 87 | 0.0025; 0.0027 | 75 | 0 | 75 | 0.02; 0.0014 | 96 |
| Fludioxonil | 111 | 0.005; 0.0053 | 75 | 0 | 85 | 0.5; 0.034 | 96 |
| Metamitron | 104 | 8; 8.5 | 75 | 1 | 89 | 1; 0.069 | 96 |
| Pirimicarb | 134 | 0.3; 0.24 | 75 | 2 | 97 | 0.0025; 0.00017 | 96 |

##### Exposure concentrations

Soil concentrations of the five active substances were measured by LC-MS/MS at the start (one sample per concentration level, before the temperature treatments) and at the end of the test (per temperature). Values below the LOQ were set to LOQ/2. For each concentration level and temperature, the exposure concentration of each substance was calculated as the geometric mean of the start and end concentration, and the mixture concentration as the sum of the five substances (Table SI.A.4.9). The C8 end sample at 24 °C was missing and was replaced by the mean of the C8 geometric means at the other temperatures. Concentration changes during the exposure (end/start ratio) were tested per compound with a linear model log(end/start) ~ T + SWP using the TK vials (C4; Table SI.B.2). Measured concentrations were close to nominal (median measured/nominal ratio 0.99, range 0.66–1.3 for C2–C8; Table SI.A.4.9). During the exposure, metamitron and pirimicarb decreased (median end/start ratio 0.86 and 0.81), more so at higher temperatures (p = 0.03 and 0.02), whereas clomazone, fludioxonil and difenoconazole were stable (Table SI.B.2).

##### Internal concentrations

Body residues (recovery-corrected, mg kg^-1^ wet weight, ww) were measured in pooled samples of 40 adults. Bioaccumulation factors (BAF, kg dry soil kg^-1^ ww) were calculated with the soil concentration at the start (day 7) or at the end (day 28) of the exposure. Biotransformation products (TPs) were quantified in the same extracts. We report the 12 TPs that were modelled in the previous study (Table SI.A.5.3); ^1^ four of them (4′,5-dihydroxy-clomazone, hydroxymethyl-metamitron, pirimicarb-desamido and pirimicarb-hydroxy) were semi-quantified with the calibration of the parent compound, or of aromatic-hydroxy-clomazone for 4′,5-dihydroxy-clomazone (Table SI.A.4.7). TP residues were recovery-corrected as for the parents, and values below the LOQ were set to LOQ/2, with the LOQ converted per sample.

Supplementary Table SI.A.4.9: Nominal and measured mixture concentrations (sum of the five active substances; geometric mean of start and end concentration; mg kg^-1^ dry soil) per concentration level and temperature. Ratio = measured/nominal. * C8 at 24 °C: end sample missing, replaced as described in SI.A.4.

| **Level** | **Nominal (mg kg^-1^ dry soil)** | **Measured 15 °C (mg kg^-1^ dry soil)** | **Measured 20 °C (mg kg^-1^ dry soil)** | **Measured 24 °C (mg kg^-1^ dry soil)** | **Measured 26 °C (mg kg^-1^ dry soil)** | **Ratio (range)** |
| --- | --- | --- | --- | --- | --- | --- |
| C1 | 0.8 | 0.8 | 0.7 | 2.1 | 0.8 | 0.93–2.64 |
| C2 | 8.2 | 7.3 | 8.1 | 10.7 | 6.4 | 0.78–1.31 |
| C3 | 20.5 | 14.0 | 13.5 | 16.3 | 14.3 | 0.66–0.80 |
| C4 | 41.0 | 41.4 | 43.8 | 47.2 | 40.2 | 0.98–1.15 |
| C5 | 61.4 | 65.7 | 68.6 | 59.8 | 61.1 | 0.97–1.12 |
| C6 | 81.9 | 78.9 | 77.6 | 91.4 | 76.8 | 0.94–1.12 |
| C7 | 102.4 | 109.2 | 109.7 | 127.8 | 102.3 | 1.00–1.25 |
| C8 | 180.2 | 185.4 | 177.3 | 172.3* | 154.1 | 0.85–1.03 |

#### SI.A.5 Bioaccumulation and biotransformation

This section describes the statistical analysis of the BAFs, the TK scaling factor used to test whether internal exposure explains the temperature effects and the biotransformation products of the previous study. log_10_(BAF) was analyzed with a linear mixed model with compound × (T + SWP + day) as fixed effects and sample as random intercept (lme4); terms were tested by likelihood-ratio tests (Table SI.A.5.1). Per compound and day, temperature slopes (fold change per °C) and SWP slopes (fold change per doubling of the suction, log_2_|SWP|) were estimated by linear regression and BH-adjusted (Table SI.B.5). One tissue sample (24 °C, −5 kPa, day 28, replicate 1) was excluded from all analyses, because its residuals of log_10_(body residue) were unusually low for all five compounds (|z| > 2, mean z = −4.9; Table SI.A.5.1).

To estimate how much of the temperature effect on toxicity could be explained by TK, the BAF change at each temperature relative to 20 °C at −5 kPa, the soil water potential of the effect tests (marginal means over both sampling days from the mixed model with the compound-specific T × SWP interaction; Table SI.A.5.1), was averaged across the five compounds, weighted by the toxic-unit contribution of each compound to the measured mixture (share of the compound in the measured composition at C4–C8, SI.A.7, divided by its single-substance *EC_10_*; weights: clomazone 0.161–0.172, difenoconazole 0.183–0.194, fludioxonil 0.232–0.247, metamitron 0.294–0.311 and pirimicarb 0.083–0.112, depending on the temperature). The resulting TK scaling factor (1.284, 1.000, 1.469 and 0.971 at 15, 20, 24 and 26 °C) was used to rescale the concentration axis of the 20 °C curve, and the predicted *EC_x_* were compared with the observed (Table SI.A.7.1).

Supplementary Table SI.A.5.1: Linear mixed model of log_10_(BAF) (compound × (T + SWP + day), random intercept per tissue sample; 450 observations of 90 samples): likelihood-ratio tests. SD of the sample effect 0.169, residual SD 0.203 (log_10_ units).

| **Test** | **χ²** | **df** | **p** |
| --- | --- | --- | --- |
| temperature (all terms) | 79.6 | 15 | < 0.001 |
| temperature × compound | 78.3 | 12 | < 0.001 |
| water potential (all terms) | 71.5 | 15 | < 0.001 |
| water potential × compound | 51.2 | 12 | < 0.001 |
| T × water potential (common to all compounds) | 26.7 | 9 | 0.002 |
| T × water potential (compound-specific) | 108.6 | 45 | < 0.001 |
| T × SWP + T × day added | 29.7 | 12 | 0.003 |

Supplementary Table SI.A.5.2: Estimated marginal means of the BAF (kg dry soil kg^-1^ ww; 95 % CI) per compound and temperature (averaged over SWP and day) and per compound and SWP (averaged over temperature and day).

| **BAF (kg dry soil kg^-1^ww)** | **15 °C** | **20 °C** | **24 °C** | **26 °C** | **−5 kPa** | **−10 kPa** | **−20 kPa** | **−40 kPa** |
| --- | --- | --- | --- | --- | --- | --- | --- | --- |
| Clomazone | 0.39 | 0.55 | 0.76 | 1.1 | 0.62 | 0.77 | 0.58 | 0.66 |
| Difenoconazole | 0.034 | 0.038 | 0.045 | 0.038 | 0.030 | 0.060 | 0.043 | 0.029 |
| Fludioxonil | 0.20 | 0.21 | 0.18 | 0.20 | 0.25 | 0.24 | 0.18 | 0.15 |
| Metamitron | 0.13 | 0.097 | 0.071 | 0.082 | 0.13 | 0.13 | 0.082 | 0.055 |
| Pirimicarb | 0.081 | 0.071 | 0.075 | 0.077 | 0.073 | 0.12 | 0.079 | 0.048 |

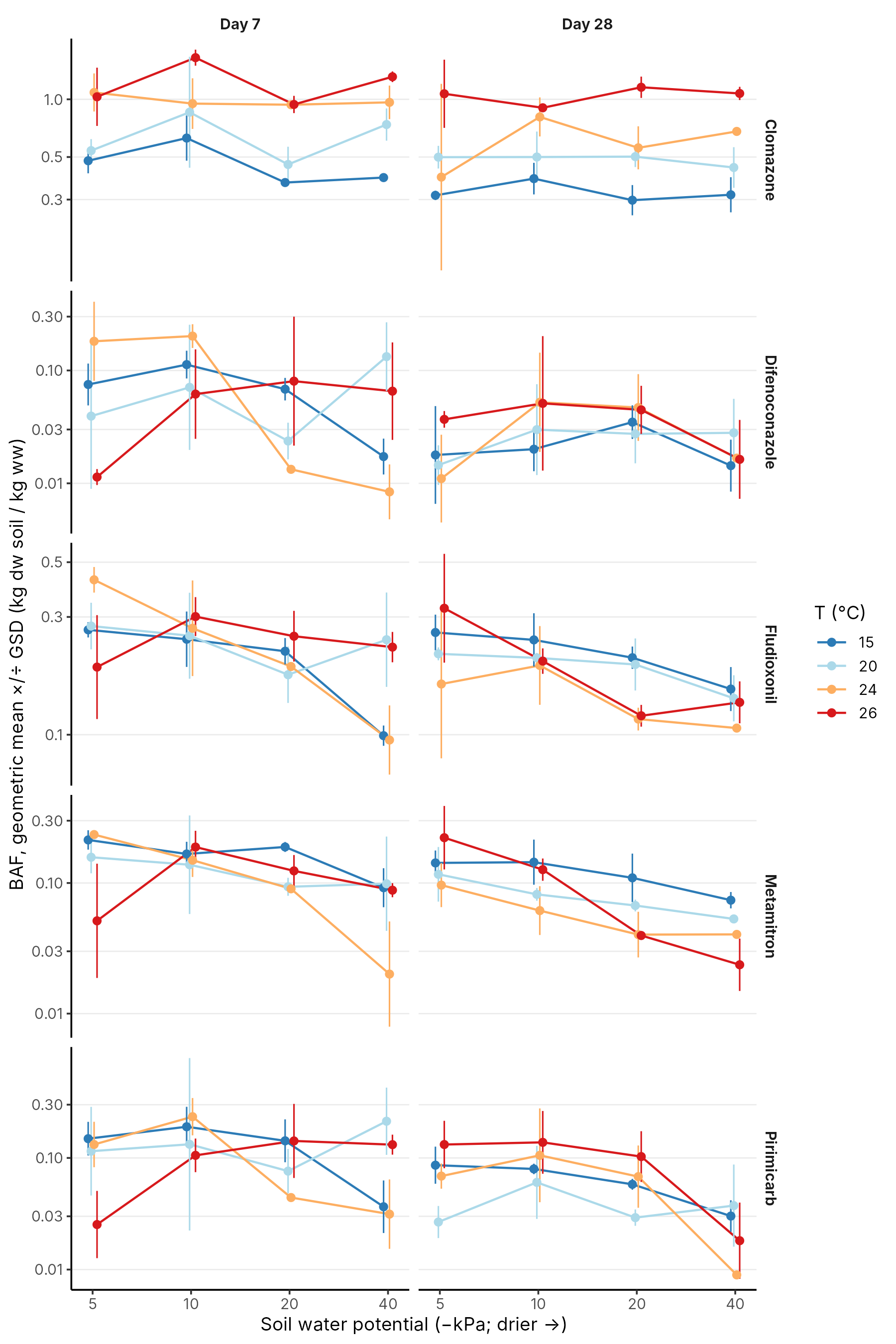

Supplementary Figure SI.A.5.1: Bioaccumulation factors of the five compounds against soil water potential, per temperature and sampling day (day 7 and day 28). Points: geometric mean of the replicate samples; error bars: ×/÷ geometric SD.

For metamitron and pirimicarb, the decrease of the BAF in drier soil was stronger at day 28 than at day 7 (Table SI.B.5). This differs from phenanthrene in *F. candida*: dry soil lowered its uptake rate by about 40 %, so that the BAF was lower than in moist soil after two weeks ^18^, but its elimination also increased less over time, and after four weeks the BAF in dry soil was higher than in moist soil. ^19^ For the pesticides of the present study, the slower uptake in dry soil was thus apparently not compensated for by slower elimination. Equilibrium partitioning would predict the opposite: in drier soil, the same amount of sorbed compound is in contact with less pore water, so the pore-water concentration, and thus the BAF, should stay similar or increase slightly, as most of the compound is sorbed. The lower BAFs therefore point to reduced water-mediated uptake rather than lower availability.

At 20 °C and day 7, the BAFs of clomazone, fludioxonil and pirimicarb matched the kinetic BAFs of the previous study (0.95–1.15-fold), whereas those of metamitron and difenoconazole were 2.0–2.4-fold lower.^1^ From day 7 to day 28, the BAF decreased 4.3-fold for pirimicarb, 2.7-fold for difenoconazole and 1.3–1.4-fold for metamitron and fludioxonil, but not for clomazone, whereas the BTP/P of metamitron, difenoconazole and pirimicarb increased 1.5–1.8-fold (Table SI.B.6). Biotransformation thus increased with exposure time, i.e. a possible metabolic adaptation, as discussed in the previous study.

##### Biotransformation products

TPs quantified in ≥ 50 % of the tissue samples were summed per parent (molar). The molar ratio of the summed TPs to the parent in the tissue (BTP/P) describes the extent of biotransformation, and the total-residue BAF (parent + TPs, molar, relative to the parent in soil, i.e. BAF × (1 + BTP/P)) describes the accumulation irrespective of transformation. Both were log10-transformed and analyzed with the same mixed model as the BAF (Tables SI.A.5.4 and SI.A.5.5) and with temperature slopes per compound and day (Table SI.B.5), without the excluded sample. At 20 °C and −5 kPa, they were compared with the steady-state ratio k_m_/k_em_ and the total residue BAF_kin_ × (1 + *k_m_*/*k_em_*) of the parent–metabolite model of the previous study (Table SI.B.6). Pirimicarb desmethyl-formamido (quantified in 24 of 90 samples) and pirimicarb hydroxy (not quantified) were not summed. Fludioxonil CGA 339833 had no value in 21 samples, so the fludioxonil BTP/P and total-residue BAF are based on the other samples. In the soil at C4, all TPs except clomazone hydroxy, metamitron hydroxy and pirimicarb desmethyl-formamido were below the LOQ, so the TPs in the animals were formed mainly by biotransformation (Table SI.A.5.3). Residues of the single TPs are shown in Figure SI.A.5.3 and given per sample in Table SI.B.16.

Supplementary Table SI.A.5.3: Biotransformation products (BTPs) reported (those modelled in the previous study): quantification in the tissue samples (N = 90 without the excluded sample; CGA 339833: no value in 21 samples) and in the soil at C4 (start and end, all temperatures and SWPs), median tissue residue of the quantified samples, collembolan recovery and LOQ (in extract). QE: semi-quantified with the calibration of the parent compound or, for dihydroxy-clomazone, of aromatic-hydroxy-clomazone (Table SI.A.4.7; no recovery). Summed: included in BTP/P and total-residue BAF (quantified in ≥ 50 % of the samples).

| **Parent** | **BTP** | **Tissue: quantified (n/N)** | **Tissue: median (mg kg^-1^ ww)** | **Recovery (%)** | **LOQ (µg L^-1^; median mg kg^-1^ ww)** | **Soil C4: quantified (n/N)** | **Summed** |
| --- | --- | --- | --- | --- | --- | --- | --- |
| Clomazone | dihydroxy (QE) | 90/90 | 0.082 | – | 0.0025; 0.00017 | 0/20 | yes |
| Clomazone | hydroxy | 90/90 | 4.8 | 91 | 0.0025; 0.00017 | 12/20 | yes |
| Difenoconazole | ketone (CGA 205374) | 90/90 | 0.0049 | 102 | 0.0025; 0.00017 | 0/20 | yes |
| Difenoconazole | alcohol | 90/90 | 0.039 | 65 | 0.0025; 0.00027 | 0/20 | yes |
| Fludioxonil | CGA 339833 | 37/69 | 0.17 | 36 | 0.5; 0.095 | 0/20 | yes |
| Fludioxonil | CGA 192155 | 58/90 | 0.0086 | 68 | 0.025; 0.0025 | 0/20 | yes |
| Metamitron | desamino | 90/90 | 0.67 | 100 | 0.05; 0.0035 | 0/20 | yes |
| Metamitron | hydroxy (QE) | 90/90 | 0.78 | – | 0.02; 0.0014 | 2/20 | yes |
| Pirimicarb | desmethyl-formamido | 24/90 | 0.00036 | 98 | 0.0025; 0.00017 | 20/20 | no |
| Pirimicarb | desmethyl | 73/90 | 0.024 | 90 | 0.05; 0.0035 | 0/20 | yes |
| Pirimicarb | desamido (QE) | 90/90 | 0.029 | – | 0.0025; 0.00017 | 0/20 | yes |
| Pirimicarb | hydroxy (QE) | 0/90 | – | – | 0.0025; 0.00017 | 0/20 | no |

Supplementary Table SI.A.5.4: Linear mixed models of log_10_(BTP/P) and log_10_(total-residue BAF) (compound × (T + SWP + day), random intercept per tissue sample; 429 observations of 90 samples): likelihood-ratio tests. SD of the sample effect 0.13 and 0.13, residual SD 0.24 and 0.15 (log10 units; BTP/P and total-residue BAF).

| **Response** | **Test** | **χ²** | **df** | **p** |
| --- | --- | --- | --- | --- |
| log_10_(BTP/P) | temperature (all terms) | 52.3 | 15 | < 0.001 |
| log_10_(BTP/P) | temperature × compound | 39.5 | 12 | < 0.001 |
| log_10_(BTP/P) | water potential (all terms) | 72.9 | 15 | < 0.001 |
| log_10_(BTP/P) | water potential × compound | 59.8 | 12 | < 0.001 |
| log_10_(BTP/P) | T × water potential (common) | 17.5 | 9 | 0.041 |
| log_10_(total-residue BAF) | temperature (all terms) | 113.8 | 15 | < 0.001 |
| log_10_(total-residue BAF) | temperature × compound | 103.8 | 12 | < 0.001 |
| log_10_(total-residue BAF) | water potential (all terms) | 78.1 | 15 | < 0.001 |
| log_10_(total-residue BAF) | water potential × compound | 56.5 | 12 | < 0.001 |
| log_10_(total-residue BAF) | T × water potential (common) | 21.8 | 9 | 0.0096 |

Supplementary Table SI.A.5.5: Estimated marginal means of the molar ratio of the summed BTPs to the parent (BTP/P) and of the total-residue BAF (kg dry soil kg^-1^ ww) per compound and temperature (averaged over SWP and day) and per compound and SWP (averaged over temperature and day).

| **Response** | **Compound** | **15 °C** | **20 °C** | **24 °C** | **26 °C** | **−5 kPa** | **−10 kPa** | **−20 kPa** | **−40 kPa** |
| --- | --- | --- | --- | --- | --- | --- | --- | --- | --- |
| BTP/P | Clomazone | 0.47 | 0.48 | 0.55 | 0.63 | 0.49 | 0.51 | 0.60 | 0.53 |
| BTP/P | Difenoconazole | 1.1 | 0.95 | 0.90 | 1.3 | 1.6 | 0.58 | 0.98 | 1.4 |
| BTP/P | Fludioxonil | 0.048 | 0.061 | 0.098 | 0.083 | 0.046 | 0.061 | 0.076 | 0.11 |
| BTP/P | Metamitron | 0.59 | 1.0 | 1.4 | 1.7 | 0.97 | 1.0 | 1.0 | 1.4 |
| BTP/P | Pirimicarb | 1.1 | 1.00 | 1.1 | 1.1 | 1.7 | 0.82 | 0.83 | 1.1 |
| Total-residue BAF | Clomazone | 0.57 | 0.83 | 1.2 | 1.8 | 0.92 | 1.2 | 0.93 | 1.0 |
| Total-residue BAF | Difenoconazole | 0.080 | 0.082 | 0.10 | 0.099 | 0.084 | 0.11 | 0.093 | 0.080 |
| Total-residue BAF | Fludioxonil | 0.22 | 0.22 | 0.20 | 0.23 | 0.27 | 0.25 | 0.19 | 0.17 |
| Total-residue BAF | Metamitron | 0.22 | 0.20 | 0.17 | 0.22 | 0.27 | 0.26 | 0.17 | 0.13 |
| Total-residue BAF | Pirimicarb | 0.18 | 0.15 | 0.17 | 0.17 | 0.20 | 0.24 | 0.15 | 0.11 |

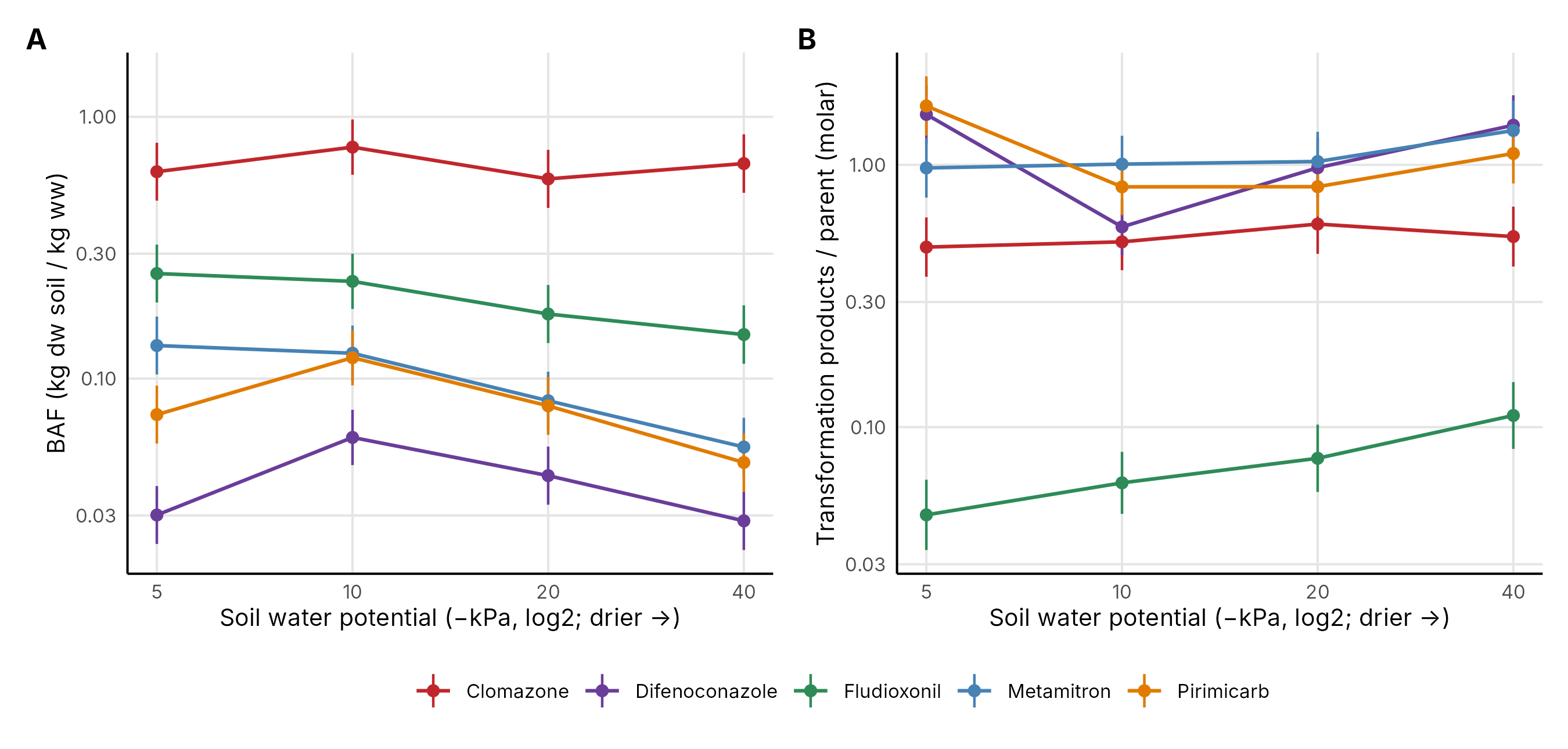

Supplementary Figure SI.A.5.2: Bioaccumulation factors (BAF, kg dry soil kg^-1^ wet weight; a) and molar ratio of the summed biotransformation products to the parent in the tissue (BTP/P; b) of the five mixture components in adult F. candida exposed to C4 (41 mg kg^-1^), against soil water potential (log_2_ scale; drier soil to the right). Points: estimated marginal means (± 95 % CI) of the linear mixed models, averaged over both sampling days (7 and 28) and over the measured soil temperatures.

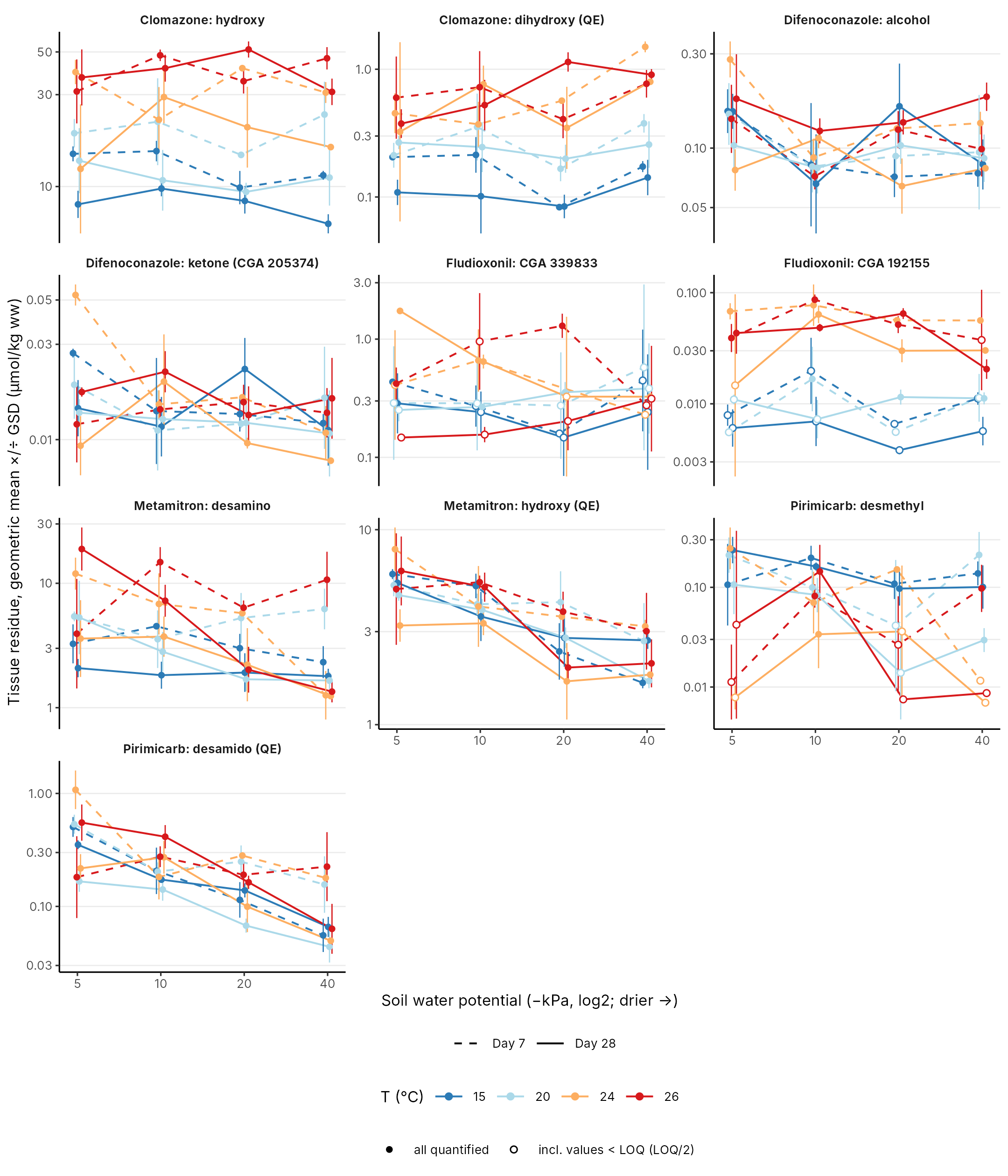

Supplementary Figure SI.A.5.3: Tissue residues (geometric mean ×/÷ geometric SD of three pooled samples, µmol kg^-1^ ww) of the biotransformation products quantified in ≥ 50 % of the samples against soil water potential, per temperature and sampling day (dashed: day 7; solid: day 28). Open symbols: the geometric mean includes values below the LOQ (set to LOQ/2). QE: semi-quantified (Table SI.A.5.3).

For metamitron, desamino-metamitron (deamination) and hydroxy-metamitron (hydroxylation) were analyzed separately as molar ratios to the parent in the tissue, with log(ratio) ~ T + SWP + day (factors; marginal means per temperature) and log(ratio) ~ 1/T + log_2_|SWP| + day with the measured soil temperature in K (Table SI.A.5.6; Figure SI.A.5.4). From 15 to 26 °C, the desamino ratio increased 3.9-fold and the hydroxy ratio 1.9-fold, and the ratio of desamino- to hydroxy-metamitron increased from 0.73 to 1.5. Drier soil increased the desamino ratio (1.14-fold per doubling of the suction), and the hydroxy ratio was 1.4-fold higher at day 28 than at day 7. Desamino-metamitron was below the LOQ in all soil samples at C4 (Table SI.A.5.3), so it was formed in the animals.

Supplementary Table SI.A.5.6: Metamitron pathways: molar ratio of desamino- and hydroxy-metamitron to the parent in the tissue (marginal means per temperature, averaged over SWP and day) estimated as the slope of log(ratio) against 1/T), change per doubling of the SWP and from day 7 to day 28.

| **BTP / parent** | **n** | **15 °C** | **20 °C** | **24 °C** | **26 °C** | **26/15 °C** | **Per SWP doubling (p)** | **Day 28/day 7 (p)** |
| --- | --- | --- | --- | --- | --- | --- | --- | --- |
| desamino-metamitron | 90 | 0.24 | 0.50 | 0.69 | 0.96 | 3.9 | 1.14 (< 0.001) | 0.96 (0.61) |
| hydroxy-metamitron | 90 | 0.33 | 0.48 | 0.60 | 0.63 | 1.9 | 1.07 (0.17) | 1.4 (0.0015) |

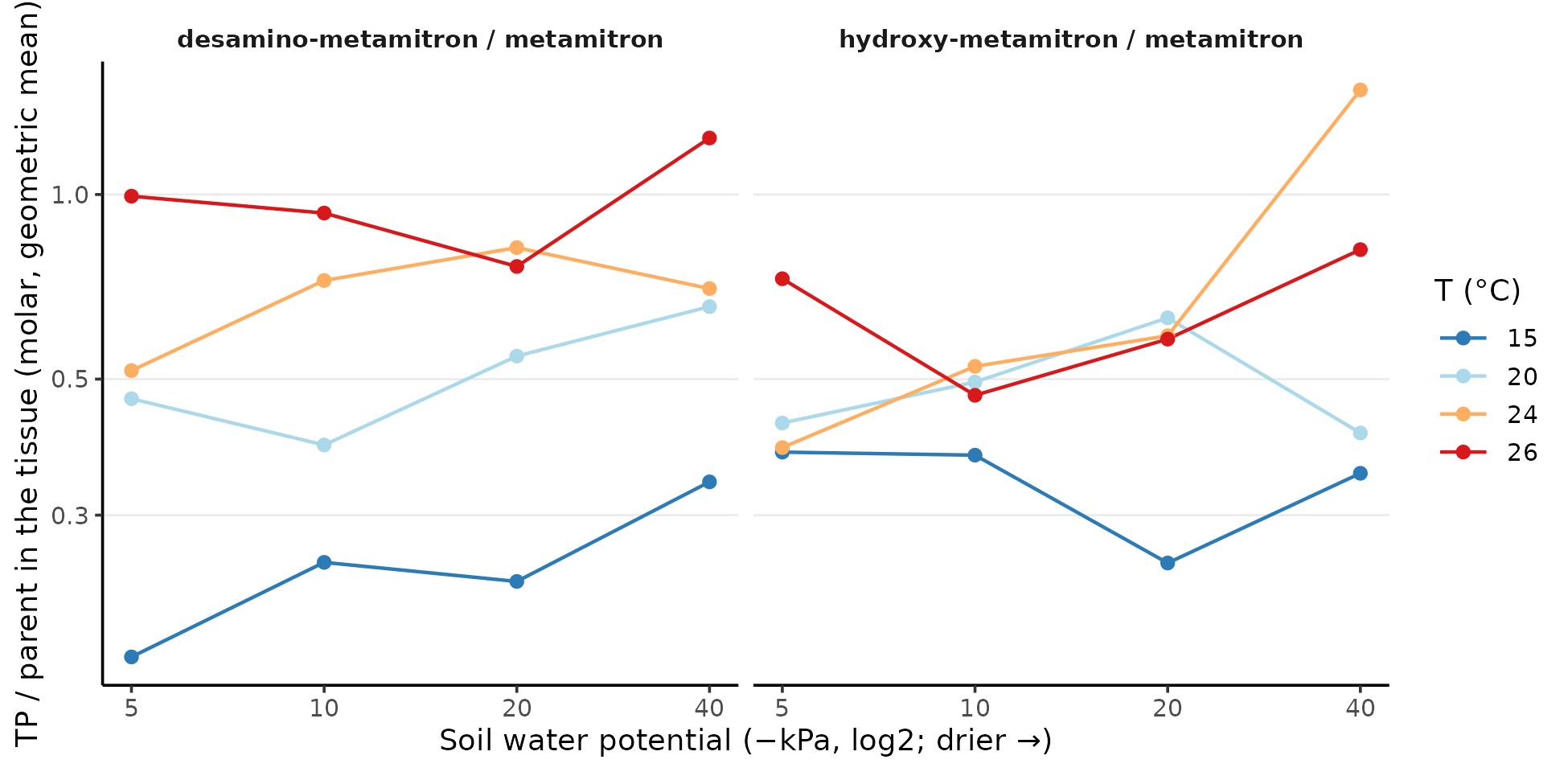

Supplementary Figure SI.A.5.4: Molar ratio of desamino- and hydroxy-metamitron to metamitron in the tissue (geometric mean of both sampling days) against soil water potential, per temperature.

Difenoconazole-alcohol, the only BTP with effect data for collembolans (SI.A.7), was analyzed in the same way as the metamitron BTPs, with log_10_(residue) and log_10_(ratio to the parent) ~ T + log_2_|SWP| + day (n = 90 samples, all quantified; Table SI.A.5.7). Neither its residue nor its ratio to the parent changed significantly with temperature, but its ratio to the parent increased 2.2-fold from day 7 to day 28.

Supplementary Table SI.A.5.7: Difenoconazole-alcohol in the tissue: change of the residue and of its molar ratio to difenoconazole with temperature (per °C), soil water potential (per doubling of the suction) and sampling day (linear models on log10 scale).

| **Response** | **Term** | **Fold change** | **p** |
| --- | --- | --- | --- |
| tissue residue | per °C | 1.02 | 0.07 |
| tissue residue | per SWP doubling | 0.91 | 0.024 |
| tissue residue | day 28 / day 7 | 1.00 | 0.99 |
| ratio to parent (molar) | per °C | 1.00 | 0.96 |
| ratio to parent (molar) | per SWP doubling | 1.04 | 0.69 |
| ratio to parent (molar) | day 28 / day 7 | 2.16 | < 0.001 |

For clomazone, the total-residue BAF increased like the parent BAF (3.2-fold from 15 to 26 °C) and the BTP/P only slightly (1.3-fold). The BTP/P of difenoconazole, fludioxonil and pirimicarb showed no significant temperature trend (Table SI.B.5). In drier soil, the total-residue BAFs of metamitron, pirimicarb and fludioxonil decreased by 39–51 %, like the parent BAFs (Table SI.A.5.5). At 20 °C, the BTP/P of metamitron was close to the steady-state ratio of the previous study (0.75–1.1 vs 1.1), and those of the other compounds were within a factor of four (Table SI.B.6).^1^

#### SI.A.6 Concentration–response modeling

Juvenile numbers and total juvenile biomass per vial were expressed as % of the mean control (n = 5) of the respective temperature and fitted with a two-parameter Weibull type 1 model (lower and upper limit fixed at 0 and 100 %; free slope and location) in the drc package. The same model was used for all temperatures and both endpoints so that effect concentrations are directly comparable.

The 95 % confidence intervals of *EC_10_*, *EC_20_* and *EC_50_* were obtained from a parametric bootstrap (1000 data sets simulated from the fitted curve plus normally distributed residuals with the residual standard deviation of the fit, each refitted in the same way; bias-corrected percentile intervals; Table SI.B.10).

Temperature shifts were expressed as the ratio *EC_x_*(20 °C) / *EC_x_*(T). The ratio was tested with the same parametric bootstrap: the ratio was calculated for each of the 1000 pairs of refitted curves, and the two-sided p-value was twice the smaller share of ratios ≤ 1 or ≥ 1 (minimum 1/1000; Table SI.B.7).

Biomass-based and count-based estimates were compared by the amplification ratio (1 − EC_biomass_ / EC_count_) × 100. Its 95 % confidence interval (bias-corrected percentile interval) and p-value (twice the smaller share of draws with an amplification ≤ 0 or ≥ 0) were obtained from a paired parametric bootstrap: because count and biomass were measured in the same vials, their residuals were drawn jointly from a bivariate normal distribution with the residual standard deviations of the two fits and the correlation of their residuals (r = 0.75–0.82), and both curves were refitted to each of 1000 simulated data sets (Table SI.B.11). In the same way, the biomass-based EC_x_ at each temperature was compared with the count-based EC_x_ at 20 °C, i.e. with the standard OECD 232 endpoint and temperature, as the ratio EC_count_ (20 °C) / EC_biomass_ (T), with paired draws at 20 °C and independent draws at the other temperatures, which are separate data sets (Table SI.B.13).

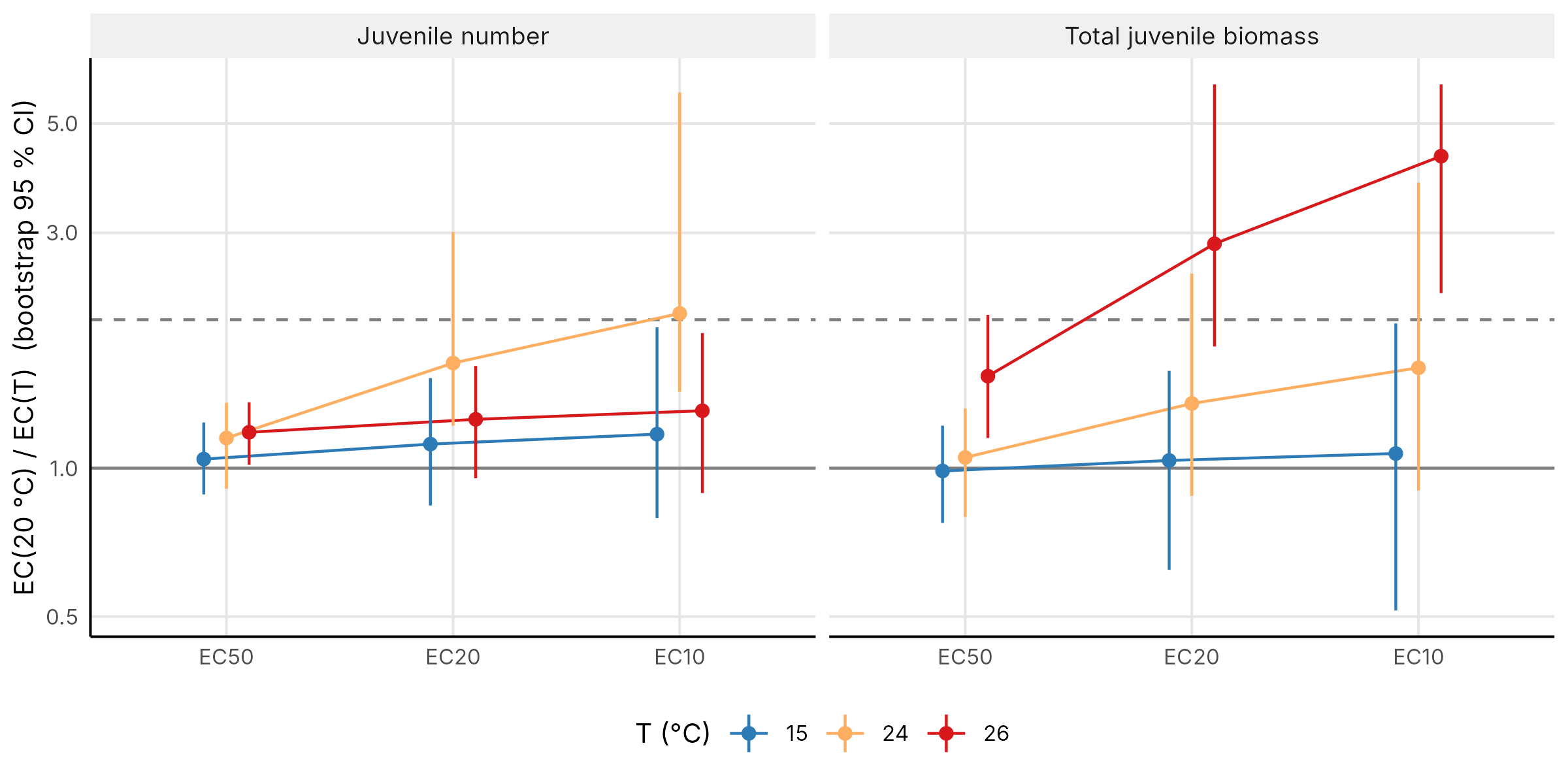

Supplementary Figure SI.A.6.1: Temperature shift of the effect concentrations, ratio EC_x_ (20 °C)/EC_x_ (T) (log scale), for juvenile number and total juvenile biomass at the EC_50_, EC_20_ and EC_10_ level, with bootstrap 95 % confidence intervals. Solid line: no shift; dashed line: 2-fold shift.

#### SI.A.7 Mixture prediction

Concentration addition (CA) predictions were calculated from the single-substance concentration-response curves of the five formulated products for *F. candida* reproduction from the previous study (data copied unchanged from its SI).^1^ The single-substance curves were refitted as in the previous study (two-parameter Weibull model W1.2; juvenile numbers relative to the control against the geometric mean of the measured start and end concentration),

$ECx,mix= \frac{1}{\sum\frac{p_{i}}{{EC}_{x,i}}}$	(Eq. 1)

EC_x,mix_ (Eq. 1) was calculated for x = 1–99 %. The previous study expressed its CA prediction for the design fractions of the EC_10_-equitoxic mixture (clomazone 0.47, difenoconazole 0.039, fludioxonil 0.17, metamitron 0.28, pirimicarb 0.046); with these fractions, the refitted curves reproduced the published prediction (*EC_10_* 41.6 vs 41.3 mg kg^-1^, *EC_50_* 74.4 vs 74.4 mg kg^-1^). Here, the fractions p_i_ were taken from the measured composition of this study, i.e. the mean share of each compound in the measured sum at C4–C8 per temperature (clomazone 0.36–0.38, difenoconazole 0.033–0.035, fludioxonil 0.18–0.19, metamitron 0.38–0.41, pirimicarb 0.017–0.024; Table SI.B.17). The measured mixture contained relatively less pirimicarb and difenoconazole than designed and therefore fewer toxic units per mg kg^-1^ (0.021 vs 0.023 TU per mg kg^-1^, based on the single-substance EC_10_). Uncertainty was propagated as in the previous study by a parametric bootstrap (log-normal draws of each single-substance EC_x_ from its estimate and standard error, B = 10 000), and the bootstrap median was used as the prediction (EC_10_ 44.0–45.0 mg kg^-1^, 95 % CI 29.5–58.3; EC_50_ 88.4–92.8 mg kg^-1^). Predicted and observed effect concentrations were compared by the model deviation ratio, MDR = EC_predicted_ / EC_observed_, where values between 0.5 and 2 indicate agreement with CA (Table SI.A.7.1).

Supplementary Table SI.A.7.1: Predicted and observed effect concentrations (mg kg^-1^) and model deviation ratios (MDR = predicted/observed; 95 % CIs: IA and TK-scaled from the bootstrap of the 20 °C curve, CA from the bootstrap of the single-substance curves, observed from Table SI.B.10) of the a priori prediction models used in the main text. IA = independent action of temperature and mixture (20 °C curve scaled by the control response at T); TK-scaled = IA with the concentration axis rescaled by the TK scaling factor (SI.A.5); CA = concentration addition of the single-substance curves of the previous study for the measured mixture composition at each temperature (SI.A.7; bootstrap-median curve).

| **Endpoint** | **T (°C)** | **Model** | **EC_10_ pred. (mg kg^-1^; 95 % CI)** | **EC_10_ obs. (mg kg^-1^ ;95 % CI)** | **MDR EC_10_** | **EC_50_ pred. (mg kg^-1^;95 % CI)** | **EC_50_ obs. (mg kg^-1^ ;95 % CI)** | **MDR EC_50_** |
| --- | --- | --- | --- | --- | --- | --- | --- | --- |
| biomass | 15 | IA, 20 °C curve × control at T | 43 (15–61) | 40 (20–54) | 1.07 | 95 (81–112) | 96 (84–112) | 0.99 |
| biomass | 15 | TK-scaled IA (20 °C) | 33 (12–48) | 40 (20–54) | 0.83 | 74 (63–87) | 96 (84–112) | 0.77 |
| biomass | 24 | IA, 20 °C curve × control at T | 43 (15–61) | 27 (11–36) | 1.60 | 95 (81–112) | 90 (79–110) | 1.05 |
| biomass | 24 | TK-scaled IA (20 °C) | 29 (10–42) | 27 (11–36) | 1.09 | 64 (55–76) | 90 (79–110) | 0.72 |
| biomass | 26 | IA, 20 °C curve × control at T | 43 (15–61) | 10 (2.7–16) | 4.29 | 95 (81–112) | 62 (49–80) | 1.54 |
| biomass | 26 | TK-scaled IA (20 °C) | 44 (16–63) | 10 (2.7–16) | 4.42 | 98 (83–115) | 62 (49–80) | 1.58 |
| count | 15 | CA of single substances, measured composition | 44 (30–57) | 52 (31–65) | 0.85 | 88 (76–99) | 111 (102–131) | 0.80 |
| count | 15 | IA, 20 °C curve × control at T | 61 (36–73) | 52 (31–65) | 1.17 | 116 (108–131) | 111 (102–131) | 1.04 |
| count | 15 | TK-scaled IA (20 °C) | 48 (28–57) | 52 (31–65) | 0.91 | 90 (84–102) | 111 (102–131) | 0.81 |
| count | 20 | CA of single substances, measured composition | 44 (30–57) | 61 (36–73) | 0.72 | 89 (77–100) | 116 (108–131) | 0.77 |
| count | 24 | CA of single substances, measured composition | 44 (30–57) | 30 (11–39) | 1.50 | 89 (78–100) | 101 (91–125) | 0.89 |
| count | 24 | IA, 20 °C curve × control at T | 61 (36–73) | 30 (11–39) | 2.06 | 116 (108–131) | 101 (91–125) | 1.15 |
| count | 24 | TK-scaled IA (20 °C) | 42 (25–50) | 30 (11–39) | 1.40 | 79 (74–89) | 101 (91–125) | 0.78 |
| count | 26 | CA of single substances, measured composition | 45 (30–58) | 47 (33–55) | 0.96 | 93 (79–104) | 98 (92–110) | 0.95 |
| count | 26 | IA, 20 °C curve × control at T | 61 (36–73) | 47 (33–55) | 1.31 | 116 (108–131) | 98 (92–110) | 1.18 |
| count | 26 | TK-scaled IA (20 °C) | 63 (38–75) | 47 (33–55) | 1.35 | 120 (112–135) | 98 (92–110) | 1.22 |

##### Internal toxic units

Internal toxic units (ITU) were calculated for C4 at −5 kPa, the soil moisture of the effect tests. The internal EC_10_ of each parent was its kinetic BAF in the previous study ^1^ times its single-substance EC_10_ (Table SI.B.17), and ITU = body residue / internal EC_10_. BTPs were included as parent equivalents (C_parent_ + rp × C_BTP_, molar), relative to the same expression at the internal EC_10_ with the BTP/P of the previous study, for the parents only (rp = 0) and with difenoconazole-alcohol (CGA 205375), the only BTP with effect data for collembolans, counted as 17 times more toxic than the parent (*F. candida* reproduction, NOEC 0.82 mg kg^-1^ vs 13.8 mg kg^-1^ for the parent at 3.4 % organic matter ^20^ other BTPs rp = 0; Table SI.A.7.2). Because the single-substance EC_10_ values of the previous study already include the BTPs formed in those tests, the BTPs change the ITU only where the BTP/P differs from the previous study. The sum of the ITU was 1.5–1.6-fold higher at 24 °C than at 20 °C and 1.0–1.1-fold at 26 °C. Rescaling the 20 °C EC_10_ with these ratios gives 38–41 (count) and 27–29 mg kg^-1^ (biomass) at 24 °C (observed 30 and 27) and 57–59 and 40–41 mg kg^-1^ at 26 °C (observed 47 and 10). Per sample, the differences between temperatures at −5 kPa were not significant (Table SI.A.7.3); across all SWPs, the ITU increased to 1.3-fold at 26 °C (T × SWP interaction, p = 0.007). The total molar residue (parents + BTPs) was 54–127 µmol kg^-1^ ww, i.e. 3–6 % of the critical body residue for baseline toxicity (2 mmol kg^-1^ ww)^1^, so baseline toxicity did not contribute to the effects.

Supplementary Table SI.A.7.2: Sum of the internal toxic units of the five compounds at C4 (−5 kPa; geometric mean of the samples of both days) for two assumptions on the toxicity of the BTPs, and the external toxic units (measured soil concentrations / single-substance EC_10_).

| **Scenario** | **15 °C** | **20 °C** | **24 °C** | **26 °C** | **24/20 °C** | **26/20 °C** |
| --- | --- | --- | --- | --- | --- | --- |
| parents only | 0.59 | 0.57 | 0.91 | 0.59 | 1.6 | 1.0 |
| difenoconazole-alcohol 17× | 0.56 | 0.55 | 0.82 | 0.59 | 1.5 | 1.1 |
| External TU (soil) | 0.88 | 0.94 | 0.99 | 0.85 | 1.1 | 0.90 |

Supplementary Table SI.A.7.3: Sum of the internal toxic units of the parents per tissue sample (geometric mean and 95 % CI per temperature) at −5 kPa and across all SWPs (samples with all five compounds).

| **Subset** | **T (°C)** | **n** | **Sum of ITU (95 % CI)** | **Ratio to 20 °C** | **p vs 20 °C (Tukey)** |
| --- | --- | --- | --- | --- | --- |
| −5 kPa (effect test) | 15 | 6 | 0.62 (0.42–0.91) | 1.0 |  |
| −5 kPa (effect test) | 20 | 6 | 0.60 (0.39–0.91) | 1.0 |  |
| −5 kPa (effect test) | 24 | 5 | 0.97 (0.45–2.1) | 1.6 | 0.14 |
| −5 kPa (effect test) | 26 | 5 | 0.66 (0.41–1.1) | 1.1 | 0.99 |
| all SWP | 15 | 24 | 0.46 (0.39–0.56) | 0.90 |  |
| all SWP | 20 | 25 | 0.52 (0.42–0.64) | 1.0 |  |
| all SWP | 24 | 18 | 0.64 (0.47–0.85) | 1.2 |  |
| all SWP | 26 | 23 | 0.67 (0.58–0.79) | 1.3 |  |

#### SI.A.8 Body size models

Mean juvenile length, mean per-juvenile dry mass and adult length and dry mass per vial (body lengths, i.e. COLLEMBOT lengths corrected for the antennae; see below) were analyzed with linear models (response ~ concentration × T) and Type II ANOVA (Table SI.B.4). Per-temperature slopes and Holm-adjusted pairwise slope contrasts were calculated with *emmeans* (Tables SI.B.8 and SI.B.9). The number of adults recovered per vial at CTRL–C7 was analyzed with a quasi-Poisson GLM (Table SI.A.8.1).

Supplementary Table SI.A.8.1: Number of adults recovered per vial at CTRL–C7 (quasi-Poisson GLM, Type II F tests; n = 132 vials). Two vials contained 11 adults (counting of the introduced animals) and were kept.

| **Term** | **df** | **F** | **p** |
| --- | --- | --- | --- |
| Concentration | 1 | 6.42 | 0.013 |
| Temperature | 3 | 2.39 | 0.072 |
| Concentration × temperature | 3 | 1.80 | 0.15 |

##### Antenna correction of the body length

COLLEMBOT measures the length of each animal including the antennae, whereas the allometric equation of Caballero et al. (2004) ^21^ and the length data of the Add-my-Pet entry ^22^ refer to body length without antennae. Body length (anterior margin of the head between the antenna bases to the posterior end of the abdomen) and the length of one antenna were therefore measured by hand with line selections in ImageJ ^23^ on eight COLLEMBOT photos (control and C7 at each temperature, −5 kPa; 66 px per mm), 408 animals in total (35 adults, 373 juveniles; body length 0.27–2.5 mm; Table SI.B.18). Each animal was measured as body, then antenna (Table SI.B.19). The antennae made up a constant fraction of the total length: log(antenna length) increased isometrically with log(body length) (slope 0.97 ± 0.02; linear mixed model with photo as random intercept), and the ratio of body length to body + antenna length depended neither on body size (likelihood-ratio test, p = 0.14) nor on temperature and treatment (p = 0.45). Body length was therefore calculated as f × COLLEMBOT length, with f = 0.829 (95 % CI 0.826–0.832; slope of body length against body + antenna length through the origin; CI from 2000 bootstrap resamples of photos; Figure SI.A.8.1; Tables SI.A.8.2 and SI.B.19). f was 0.824–0.834 per temperature and 0.837 for adults and 0.825 for juveniles, and a linear fit with intercept (body length = −0.007 + 0.835 × (body + antenna length); R^2^ = 0.995, residual SD 0.031 mm) gave almost the same body lengths. That the COLLEMBOT length corresponds to body + antenna length was checked per photo: the mean manual body + antenna length of the measured adults was 0.93–1.09 times (median 1.03) the mean length of the COLLEMBOT adults of the same vial (the n largest detections, n = number of adults counted). As f is a constant, the correction does not change the relative endpoints (% of control), the EC_x_ or their temperature shifts; it reduces all lengths by 17 % and all dry masses by 43 % (f^2.990^ = 0.572).

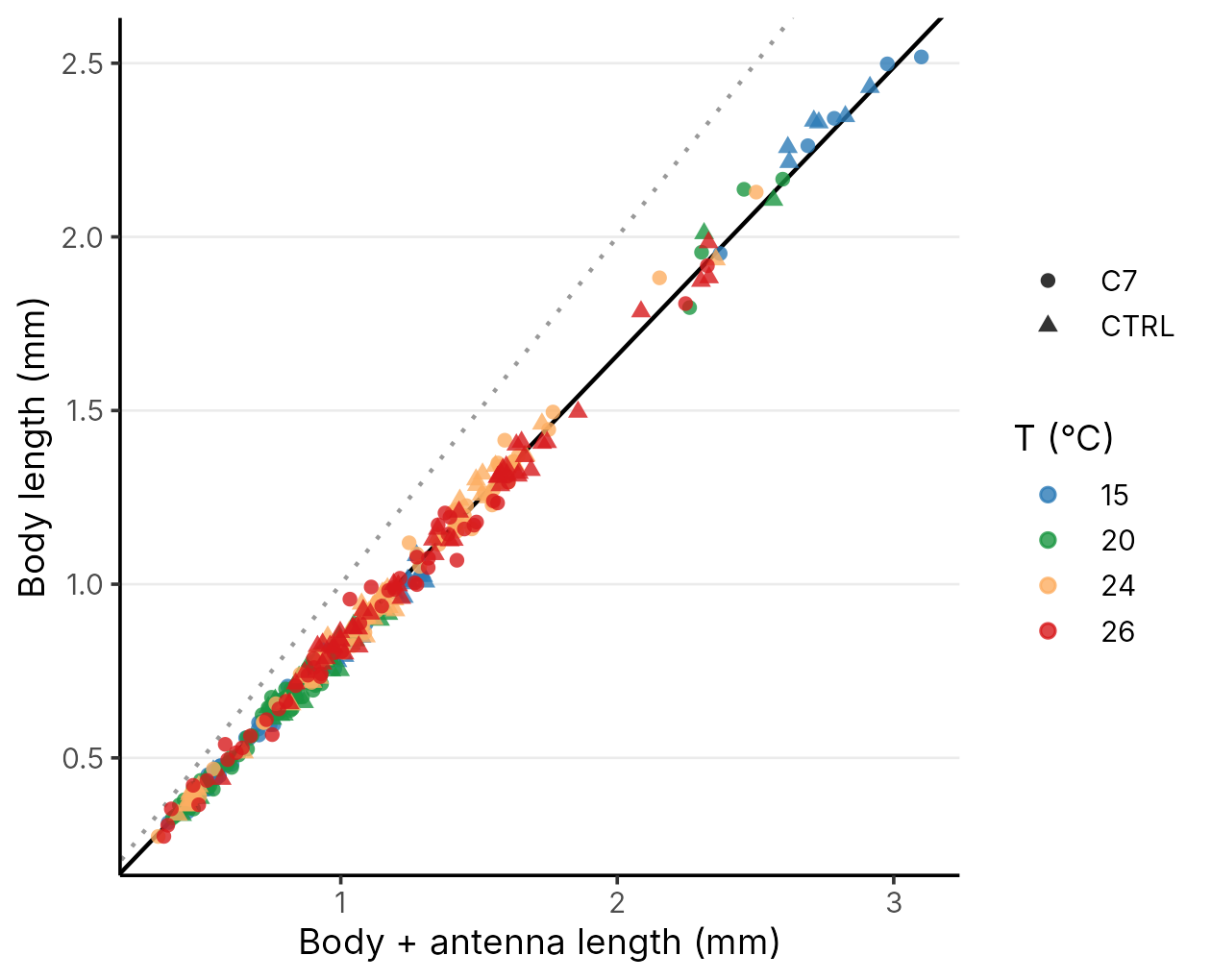

Supplementary Figure SI.A.8.1: Body length against body + antenna length of F. candida, measured by hand in ImageJ (408 animals on eight photos; colors: temperature; symbols: control and C7). Solid line: body length = 0.829 × (body + antenna length); dotted line: 1:1.

Supplementary Table SI.A.8.2: Antenna correction per photo: number of animals measured (adults), ratio of body length to body + antenna length f (slope through the origin), and mean manual body + antenna length of the measured adults divided by the mean length of the COLLEMBOT adults of the same vial. Per-animal data: Table SI.B.18; tests: Table SI.B.19.

| **Photo** | **T (°C)** | **Treatment** | **Animals (adults)** | **f** | **Manual / COLLEMBOT (adults)** |
| --- | --- | --- | --- | --- | --- |
| -5_15_C7_R4 | 15 | C7 | 49 (5) | 0.829 | 1.04 |
| -5_15_CTRL_R2 | 15 | CTRL | 50 (6) | 0.832 | 1.07 |
| -5_20_C7_R3.1 | 20 | C7 | 54 (4) | 0.828 | 1.02 |
| -5_20_CTRL_R3.3 | 20 | CTRL | 52 (2) | 0.829 | 1.09 |
| -5_24_C7_R2.1 | 24 | C7 | 52 (5) | 0.834 | 0.95 |
| -5_24_CTRL_R2 | 24 | CTRL | 51 (2) | 0.834 | 0.93 |
| -5_26_C7_R4.1 | 26 | C7 | 50 (2) | 0.820 | 1.04 |
| -5_26_CTRL_R2 | 26 | CTRL | 50 (9) | 0.827 | 0.98 |
| All |  |  | 408 (35) | 0.829 (0.826–0.832) | 1.03 (median) |

##### Body length

Control juvenile body length was similar on average at 15 and 20 °C (0.53 mm) but higher at 24 and 26 °C (0.64 and 0.73 mm). Juvenile length decreased linearly with mixture exposure at 20, 24 and 26 °C, but not significantly at 15 °C (Figure SI.A.8.2a; Table SI.B.8). The concentration × temperature interaction was significant (Table SI.B.4) and driven by 26 °C: the slope there was 2.7-fold steeper than at 20 °C and 3.6- and 6.8-fold steeper than at 24 and 15 °C, whereas the slopes at 15, 20 and 24 °C did not differ (Table SI.B.9). At 100 mg kg^-1^, juveniles were 16 % shorter at 26 °C and 3–9 % shorter at the other temperatures. Internal exposure did not explain this steeper decline, as the internal toxic units were only 1.0–1.1-fold higher at 26 °C than at 20 °C (SI.A.7).

Control adults were shorter at higher temperatures, from 2.0 mm at 15 °C to 1.7 mm at 26 °C (−14 %). Adult length declined slightly with concentration, with shallow per-temperature slopes and without concentration × temperature interaction (Figure SI.A.8.2b; Tables SI.B.4 and SI.B.8). From 0.9 mm at the start, control adults grew 2.2-fold in length at 15 °C, 2.1-fold at 20 °C and 1.9–2.0-fold at 24 and 26 °C; the specific growth rate in length was similar at 20–26 °C (0.023–0.026 d^-1^; 24 and 26 °C not significantly lower than 20 °C) and lowest at 15 °C (0.019 d^-1^; Tables SI.B.14 and SI.B.15). According to the Add-my-Pet (AmP) collection, *F. candida* reaches an ultimate body length of 2.38 mm, 5 and the control adults reached 84 % of it at 15 °C (2.0 mm) and 72–78 % at 20–26 °C (1.7–1.9 mm), so they had not completed their somatic growth during the test.

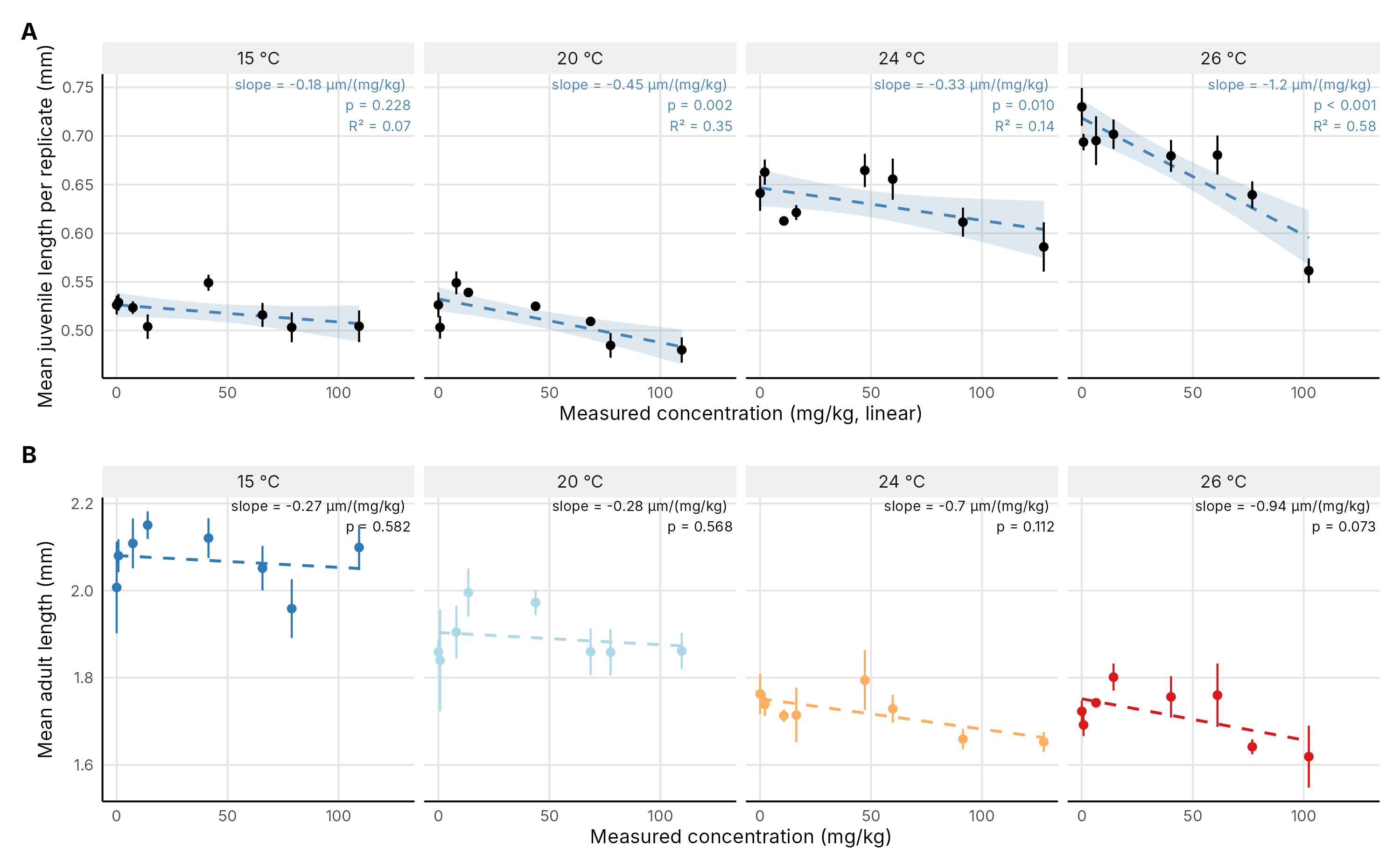

Supplementary Figure SI.A.8.2: Mean juvenile body length (a) and mean adult body length (b) of F. candida at the end of the test against the measured mixture concentration at four temperatures (body lengths, i.e. COLLEMBOT lengths corrected for the antennae). Lines: linear regressions per temperature (with 95 % confidence bands in a); points: replicate means ± SE (n = 4 replicate vials per treatment, 5 for the controls).

#### SI.A.9 Cohort analysis

For each temperature, the body lengths of all control juveniles were decomposed into Gaussian mixtures with 1–5 components of variable variance (*mclust*, modelNames "V"). The solution with the highest BIC was selected (Table SI.A.9.1). Because the lengths within one cohort are not always normally distributed (e.g. a sharp peak with long tails), one cohort can be described by two or more components. Neighboring components whose means were less than 0.10 mm apart, i.e. less than about one juvenile molt increment, were therefore combined into one cohort, starting with the closest pair, until all cohorts were at least 0.10 mm apart (Table SI.A.9.2). ^24^ The molt increment was estimated at 0.08–0.18 mm from a hatchling length of 0.31 mm ^22^ and maturity at about 0.9 mm in the sixth instar , ^25^ with juvenile instars of about 3 days at 20 °C. Each cohort corresponds to one egg batch of the adults. All juveniles were then assigned to the reference cohort with the highest summed posterior probability of its components. The number of juveniles per cohort and vial was analyzed with a quasi-binomial GLM against concentration (vials as experimental units), and p-values were adjusted for all 12 cohort tests (Benjamin–Hochberg). The overall change in cohort composition per temperature was tested with a multinomial likelihood-ratio test, with p-values from 999 permutations of the concentrations among vials (Tables SI.A.9.3 and SI.A.9.4). To see from which concentration on the cohort shares changed, each concentration was also compared with the control (quasi-binomial GLM per cohort with concentration as factor, Dunnett-adjusted; Table SI.A.9.5). Because juveniles were assigned to cohorts by length, slower growth alone also moves juveniles into smaller cohorts; cohort shifts are therefore not independent of the decline in mean length. As a sensitivity check, the mixture was also fitted separately to the juvenile lengths at each concentration, with the number of components set to the number of control cohorts (Table SI.A.9.6). These separate fits did not give comparable cohorts across concentrations, as the number and position of the components varied, and the means of the older cohorts were smaller at the highest concentrations.

Supplementary Table SI.A.9.1: Gaussian mixture models of the control juvenile lengths: BIC per number of components k (mclust convention, higher = better), minimum distance between component means, BIC-selected solution and number of cohorts after combining components less than 0.10 mm apart.

| **T (°C)** | **k** | **n juveniles** | **BIC** | **Min. separation (mm)** | **Selected (BIC)** | **Cohorts after combining** |
| --- | --- | --- | --- | --- | --- | --- |
| 15 | 1 | 3411 | 1640 | – |  |  |
| 15 | 2 | 3411 | 4417 | 0.286 |  |  |
| 15 | 3 | 3411 | 4603 | 0.082 |  |  |
| 15 | 4 | 3411 | 4781 | 0.025 | yes | 2 |
| 15 | 5 | 3411 | 4768 | 0.016 |  |  |
| 20 | 1 | 3109 | 1260 | – |  |  |
| 20 | 2 | 3109 | 3474 | 0.370 |  |  |
| 20 | 3 | 3109 | 3557 | 0.012 |  |  |
| 20 | 4 | 3109 | 3564 | 0.022 |  |  |
| 20 | 5 | 3109 | 3615 | 0.003 | yes | 3 |
| 24 | 1 | 6192 | -2475 | – |  |  |
| 24 | 2 | 6192 | 1597 | 0.415 |  |  |
| 24 | 3 | 6192 | 1734 | 0.370 |  |  |
| 24 | 4 | 6192 | 1855 | 0.053 |  |  |
| 24 | 5 | 6192 | 1902 | 0.029 | yes | 4 |
| 26 | 1 | 5692 | -2938 | – |  |  |
| 26 | 2 | 5692 | -560 | 0.484 |  |  |
| 26 | 3 | 5692 | -514 | 0.013 |  |  |
| 26 | 4 | 5692 | -447 | 0.029 | yes | 3 |
| 26 | 5 | 5692 | -456 | 0.028 |  |  |

Supplementary Table SI.A.9.2: Reference cohorts (egg batches) of the control juvenile lengths per temperature after combining the mixture components (mean, SD and weight of the combined cohort, number of components).

| **T (°C)** | **Cohort** | **Mean length (mm)** | **SD (mm)** | **Weight (%)** | **Components** |
| --- | --- | --- | --- | --- | --- |
| 15 | 1 | 0.397 | 0.050 | 64 | 2 |
| 15 | 2 | 0.745 | 0.133 | 36 | 2 |
| 20 | 1 | 0.395 | 0.062 | 67 | 3 |
| 20 | 2 | 0.720 | 0.061 | 18 | 1 |
| 20 | 3 | 0.844 | 0.115 | 15 | 1 |
| 24 | 1 | 0.385 | 0.054 | 47 | 2 |
| 24 | 2 | 0.654 | 0.086 | 21 | 1 |
| 24 | 3 | 0.888 | 0.084 | 21 | 1 |
| 24 | 4 | 1.210 | 0.117 | 12 | 1 |
| 26 | 1 | 0.478 | 0.098 | 53 | 2 |
| 26 | 2 | 0.955 | 0.176 | 41 | 1 |
| 26 | 3 | 1.341 | 0.089 | 7 | 1 |

**Supplementary Table SI.A.9.3:** Change of the cohort proportions with concentration (quasi-binomial GLM per cohort, vials as units): slope on the logit scale per mg kg^-1^, odds ratio per 100 mg kg^-1^, proportion in the control and predicted at 100 mg kg^-1^, BH-adjusted p-value.

| **T (°C)** | **Cohort mean (mm)** | **Slope (logit)** | **OR per 100 mg kg**^-1^ | **Control share** | **Share at 100 mg kg**^-1^ | **p (BH)** | **Direction** |
| --- | --- | --- | --- | --- | --- | --- | --- |
| 15 | 0.40 | -0.0044 | 0.64 | 0.637 | 0.530 | 0.019 | decreases |
| 15 | 0.74 | 0.0044 | 1.55 | 0.363 | 0.470 | 0.019 | increases |
| 20 | 0.39 | 0.0007 | 1.07 | 0.653 | 0.669 | 0.64 | no trend |
| 20 | 0.72 | 0.0076 | 2.13 | 0.236 | 0.397 | 0.019 | increases |
| 20 | 0.84 | -0.0187 | 0.15 | 0.111 | 0.019 | < 0.001 | decreases |
| 24 | 0.39 | -0.0007 | 0.94 | 0.470 | 0.453 | 0.64 | no trend |
| 24 | 0.65 | 0.0044 | 1.55 | 0.210 | 0.292 | 0.07 | no trend |
| 24 | 0.89 | -0.0049 | 0.62 | 0.206 | 0.138 | 0.032 | decreases |
| 24 | 1.21 | -0.0011 | 0.90 | 0.114 | 0.104 | 0.52 | no trend |
| 26 | 0.48 | 0.0059 | 1.81 | 0.536 | 0.676 | < 0.001 | increases |
| 26 | 0.95 | -0.0041 | 0.66 | 0.390 | 0.298 | < 0.001 | decreases |
| 26 | 1.34 | -0.0122 | 0.30 | 0.074 | 0.023 | < 0.001 | decreases |

Supplementary Table SI.A.9.4: Omnibus test of the change in cohort composition per temperature (multinomial LR test, permutation p-value, 999 permutations).

| **T (°C)** | **k** | **n vials** | **LR** | **df** | **p (permutation)** |
| --- | --- | --- | --- | --- | --- |
| 15 | 2 | 33 | 115.1 | 1 | 0.011 |
| 20 | 3 | 33 | 715.0 | 2 | 0.001 |
| 24 | 4 | 33 | 294.6 | 3 | 0.050 |
| 26 | 3 | 33 | 403.9 | 2 | 0.001 |

Supplementary Table SI.A.9.5: Odds ratio of each cohort share at each concentration relative to the control (quasi-binomial GLM per cohort with concentration as factor, vials as units). Bold: Dunnett-adjusted p < 0.05. Measured concentrations per level are given in Table SI.A.4.9; 95 % CIs and p-values in the repository (T06g_cohort_levels_vs_control.csv).

| **T (°C)** | **Cohort mean (mm)** | **C1** | **C2** | **C3** | **C4** | **C5** | **C6** | **C7** |
| --- | --- | --- | --- | --- | --- | --- | --- | --- |
| 15 | 0.40 | 1.10 | **1.68** | **1.73** | 0.93 | 0.81 | 0.95 | 0.87 |
| 15 | 0.74 | 0.91 | **0.59** | **0.58** | 1.08 | 1.23 | 1.06 | 1.15 |
| 20 | 0.39 | 1.30 | 1.22 | 1.34 | 1.26 | 0.83 | 1.41 | 1.51 |
| 20 | 0.72 | 0.67 | **0.37** | **0.41** | 0.66 | 1.89 | 1.07 | 1.10 |
| 20 | 0.84 | 1.05 | **1.90** | 1.58 | 1.13 | **0.23** | **0.23** | **0.10** |
| 24 | 0.39 | 0.72 | 0.96 | 0.96 | 0.86 | 0.61 | 0.82 | 0.96 |
| 24 | 0.65 | 1.53 | 1.46 | 1.37 | 1.15 | **2.56** | 2.25 | 1.80 |
| 24 | 0.89 | 0.87 | 0.70 | 0.83 | 0.97 | 0.45 | 0.48 | 0.56 |
| 24 | 1.21 | 1.26 | 0.96 | 0.84 | 1.19 | 1.34 | 0.86 | 0.81 |
| 26 | 0.48 | 1.04 | 1.02 | 0.95 | 1.10 | 1.09 | 1.31 | **2.59** |
| 26 | 0.95 | 1.02 | 1.08 | 1.16 | 1.02 | 1.02 | 0.92 | **0.51** |
| 26 | 1.34 | 0.78 | 0.65 | 0.67 | 0.60 | 0.64 | **0.37** | **0.06** |

Supplementary Table SI.A.9.6: Gaussian mixtures fitted separately to the juvenile lengths at each concentration (sensitivity check of the control reference; mclust, model "V", number of components = number of control cohorts of the temperature). Components sorted by mean; weight = proportion of juveniles. Source: repository table T06h_gmm_per_concentration.csv.

| **T (°C)** | **Level** | **n juveniles** | **Component 1: mean (SD), mm; weight** | **Component 2: mean (SD), mm; weight** | **Component 3: mean (SD), mm; weight** | **Component 4: mean (SD), mm; weight** |
| --- | --- | --- | --- | --- | --- | --- |
| 15 | CTRL | 3411 | 0.40 (0.04); 56 % | 0.68 (0.19); 44 % | – | – |
| 15 | C1 | 2747 | 0.42 (0.04); 59 % | 0.69 (0.19); 41 % | – | – |
| 15 | C2 | 3460 | 0.42 (0.04); 74 % | 0.82 (0.19); 26 % | – | – |
| 15 | C3 | 3321 | 0.41 (0.04); 73 % | 0.76 (0.20); 27 % | – | – |
| 15 | C4 | 2300 | 0.42 (0.04); 58 % | 0.73 (0.17); 42 % | – | – |
| 15 | C5 | 1852 | 0.39 (0.03); 47 % | 0.62 (0.16); 53 % | – | – |
| 15 | C6 | 2245 | 0.39 (0.04); 56 % | 0.64 (0.13); 44 % | – | – |
| 15 | C7 | 1632 | 0.41 (0.03); 41 % | 0.56 (0.17); 59 % | – | – |
| 20 | CTRL | 3109 | 0.39 (0.04); 37 % | 0.40 (0.08); 28 % | 0.76 (0.12); 35 % | – |
| 20 | C1 | 2881 | 0.38 (0.03); 39 % | 0.40 (0.08); 32 % | 0.79 (0.13); 29 % | – |
| 20 | C2 | 2892 | 0.42 (0.03); 36 % | 0.43 (0.08); 35 % | 0.87 (0.14); 29 % | – |
| 20 | C3 | 2561 | 0.40 (0.09); 16 % | 0.43 (0.04); 56 % | 0.85 (0.14); 27 % | – |
| 20 | C4 | 2329 | 0.40 (0.05); 29 % | 0.42 (0.03); 34 % | 0.71 (0.21); 38 % | – |
| 20 | C5 | 2091 | 0.31 (0.06); 6 % | 0.38 (0.04); 48 % | 0.67 (0.13); 47 % | – |
| 20 | C6 | 1705 | 0.37 (0.04); 27 % | 0.41 (0.02); 28 % | 0.60 (0.14); 45 % | – |
| 20 | C7 | 1718 | 0.37 (0.03); 26 % | 0.41 (0.02); 21 % | 0.56 (0.16); 53 % | – |
| 24 | CTRL | 6192 | 0.34 (0.06); 12 % | 0.40 (0.03); 31 % | 0.77 (0.21); 50 % | 1.26 (0.09); 7 % |
| 24 | C1 | 4173 | 0.39 (0.03); 24 % | 0.49 (0.13); 26 % | 0.78 (0.17); 37 % | 1.21 (0.10); 12 % |
| 24 | C2 | 4825 | 0.30 (0.05); 11 % | 0.37 (0.03); 33 % | 0.71 (0.14); 44 % | 1.20 (0.14); 12 % |
| 24 | C3 | 4354 | 0.31 (0.06); 8 % | 0.38 (0.03); 36 % | 0.68 (0.11); 29 % | 0.97 (0.23); 27 % |
| 24 | C4 | 4104 | 0.33 (0.07); 10 % | 0.40 (0.03); 31 % | 0.75 (0.16); 46 % | 1.22 (0.14); 13 % |
| 24 | C5 | 3163 | 0.37 (0.07); 31 % | 0.51 (0.02); 4 % | 0.64 (0.11); 45 % | 1.12 (0.11); 20 % |
| 24 | C6 | 2758 | 0.39 (0.07); 38 % | 0.51 (0.03); 16 % | 0.64 (0.07); 25 % | 1.03 (0.13); 21 % |
| 24 | C7 | 2982 | 0.35 (0.08); 25 % | 0.38 (0.04); 13 % | 0.57 (0.09); 37 % | 0.97 (0.19); 25 % |
| 26 | CTRL | 5692 | 0.46 (0.04); 13 % | 0.47 (0.10); 36 % | 0.98 (0.24); 51 % | – |
| 26 | C1 | 4047 | 0.42 (0.08); 49 % | 0.84 (0.14); 36 % | 1.21 (0.13); 16 % | – |
| 26 | C2 | 3427 | 0.44 (0.08); 51 % | 0.89 (0.14); 40 % | 1.27 (0.13); 9 % | – |
| 26 | C3 | 4225 | 0.44 (0.08); 51 % | 0.89 (0.12); 38 % | 1.24 (0.13); 12 % | – |
| 26 | C4 | 3702 | 0.43 (0.07); 49 % | 0.82 (0.14); 37 % | 1.20 (0.13); 13 % | – |
| 26 | C5 | 3552 | 0.43 (0.09); 43 % | 0.84 (0.21); 50 % | 1.28 (0.12); 7 % | – |
| 26 | C6 | 3133 | 0.40 (0.08); 45 % | 0.73 (0.12); 41 % | 1.15 (0.11); 15 % | – |
| 26 | C7 | 2643 | 0.37 (0.06); 47 % | 0.61 (0.10); 34 % | 0.99 (0.15); 18 % | – |

#### SI.A.10 Physiological time

To compare the test durations, they were also expressed in physiological time, i.e. as equivalent days at 20 °C: the duration was multiplied by the temperature correction factor of the physiological rates, where T is the actual mean measured temperature of the respective exposure and with the Arrhenius temperature of *F. candida* (T_A_ = 9812 K, T_ref_ = 293.15 K).

$t_{phys}=t x exp(\frac{T_{A}}{T_{ref}} -$	$\frac{T_{A}}{T_{measured}})$	(Eq. 2)

As development and metabolism are expected to run about 1.9 times faster at 26 °C than at 20 °C, the 28-day test at 26 °C corresponded to 52 days in a physiological sense at 20 °C, and the tests thus lasted 24, 28, 45 and 52 physiological days at 15, 20, 24 and 26 °C, respectively. This single-Arrhenius scaling assumes rates increase monotonically with temperature, which holds only below *F. candida*’s thermal optimum (~22–24 °C); above it, growth and reproduction are known to decline rather than keep accelerating, thus this scaling likely overestimates physiological time at 26 °C. ^22,26^At 20–26 °C, the standard duration of 28 days was kept so that the effect tests remained comparable with the OECD 232 standard test. Relative to T_ref_ at 20 °C, control reproduction per adult varied 0.77–2.1-fold per day but 0.96–1.4-fold per physiological day, and the number of cohorts per physiological day was 0.54–1.0-fold, lowest at 26 °C. Adult growth did not scale with physiological time (0.49–1.3-fold), in line with the smaller adults at 24 and 26 °C. For the EC_x_, two reference points were compared (Table SI.A.10.2; Figure SI.A.10.1): no time dependence (EC_x_ at 20 °C) and Haber’s rule in physiological time (EC_x,20 °C_ × t_phys,20 °C_/t_phys,T_). The latter assumes that effects increase in proportion to the exposure time. The count-based EC_10_ at 24 °C was below this expectation but within its confidence interval (30 vs 38 mg kg^-1^, 95 % CI 23–46), the biomass-based EC_10_ at 24 °C was at the expectation (27 vs 27 mg kg^-1^), the count-based EC_10_ at 26 °C was between the two reference points, and the biomass-based EC_10_ at 26 °C (10 mg kg^-1^) was below the expectation (23 mg kg^-1^). At 15 °C, the physiological duration was close to that at 20 °C, but the count-based EC_x_ and the biomass EC_10_ were slightly lower than at 20 °C (negative ratios). These deviations are expected from the unimodal thermal performance of *F. candida* ^26^ : a single Arrhenius temperature assumes that all rates increase exponentially with temperature, which holds only below the optimum. At 26 °C, close to the upper end of the thermal range for reproduction, control reproduction per physiological day and the number of cohorts per physiological day were lower than at 24 °C, so physiological time overestimates the effective duration, and the stronger effect at 26 °C exceeds what faster physiology can explain. A thermal performance model with deactivation above the optimum instead of a single Arrhenius temperature could account for both deviations.

Supplementary Table SI.A.10.1: Physiological test duration (temperature factor exp(T_A_/T_ref_ − T_A_/T), T_A_ 9812 K) and control performance per day and per physiological day (relative to 20 °C).

| **T (°C)** | **Days** | **Temperature factor** | **Physiological days** | **Cohorts** | **Juveniles per adult** | **Reproduction per day (rel. 20 °C)** | **per physiological day (rel. 20 °C)** | **Adult growth per physiological day (rel. 20 °C)** |
| --- | --- | --- | --- | --- | --- | --- | --- | --- |
| 15 | 42 | 0.568 | 23.8 | 2 | 74.0 | 0.77 | 1.4 | 1.3 |
| 20 | 28 | 1.01 | 28.2 | 3 | 64.0 | 1.0 | 1.0 | 1.0 |
| 24 | 28 | 1.62 | 45.3 | 4 | 133 | 2.1 | 1.3 | 0.58 |
| 26 | 28 | 1.86 | 52.0 | 3 | 114 | 1.8 | 0.96 | 0.49 |

Supplementary Table SI.A.10.2: Observed effect concentrations (mg kg^-1^) compared with no time dependence and with Haber’s rule in physiological time. Ratio of observed to expected shift = log(EC_20_ °C/EC_obs_) / log(EC_20_ °C/EC_Haber_); negative: shift in the opposite direction; > 1: shift larger than expected under Haber’s rule.

| **Endpoint** | **ECx** | **T (°C)** | **Observed (mg kg^-1^; 95 % CI)** | **No time dependence (mg kg^-1^)** | **Haber’s rule, physiological time (mg kg^-1^)** | **Observed / expected shift** |
| --- | --- | --- | --- | --- | --- | --- |
| Juvenile number | EC_10_ | 15 | 52 (31–65) | 61 | 72 | -0.95 |
| Juvenile number | EC_50_ | 15 | 111 (102–131) | 116 | 137 | -0.25 |
| Juvenile number | EC_10_ | 24 | 30 (11–39) | 61 | 38 | 1.5 |
| Juvenile number | EC_50_ | 24 | 101 (91–125) | 116 | 72 | 0.30 |
| Juvenile number | EC_10_ | 26 | 47 (33–55) | 61 | 33 | 0.44 |
| Juvenile number | EC_50_ | 26 | 98 (92–110) | 116 | 63 | 0.27 |
| Total biomass | EC_10_ | 15 | 40 (20–54) | 43 | 51 | -0.41 |
| Total biomass | EC_50_ | 15 | 96 (84–112) | 95 | 112 | 0.079 |
| Total biomass | EC_10_ | 24 | 27 (11–36) | 43 | 27 | 0.99 |
| Total biomass | EC_50_ | 24 | 90 (79–110) | 95 | 59 | 0.10 |
| Total biomass | EC_10_ | 26 | 10 (2.7–16) | 43 | 23 | 2.4 |
| Total biomass | EC_50_ | 26 | 62 (49–80) | 95 | 51 | 0.70 |

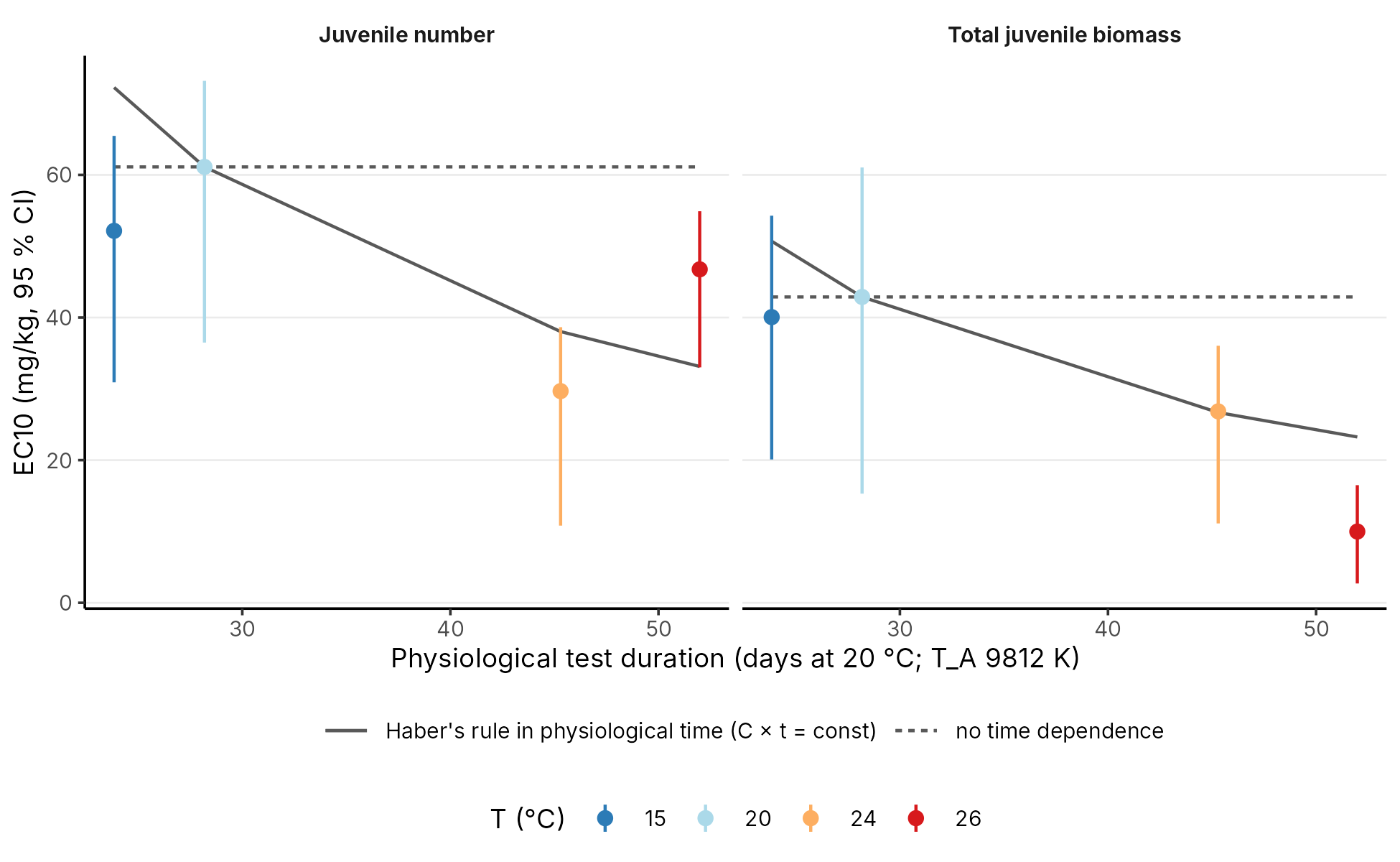

Supplementary Figure SI.A.10.1: EC10 (95 % CI) against the physiological test duration, with the expectation without time dependence (dashed) and with Haber’s rule in physiological time (solid).
